# Evaluating low-cost, low-tech eDNA sampling for vertebrate biomonitoring by non-specialists

**DOI:** 10.64898/2026.12.28.777083

**Authors:** Patrick K Nichols, Johanna Honka, Nea C Pursiainen, Saana P Röning, Johanna M Siivola, Vikke A Ahola, Konsta H A Kaasalainen, Anuka Vesterinen, Martin Grethlein, Maximilian T Schrade, Stefan Prost

**Affiliations:** Ecology & Genetics Research Unit, University of Oulu, Finland

**Keywords:** environmental DNA, metabarcoding, biodiversity assessment, passive sampling, Oxford Nanopore Technologies, method comparison

## Abstract

1. The logistical and financial demands of environmental DNA (eDNA) workflows can limit participation in biodiversity monitoring. Collection methods differ in sampling effort, equipment requirements, and taxonomic recovery, but how they perform under their respective field conditions remains poorly understood.
2. We tested whether low-cost field and laboratory methods could provide alternatives to a commercial sampling kit. In an urban coastal stream in Finland, we compared coffee filters and passive samplers paired with two extraction methods (QuickExtract and silica spin columns) alongside the Sylphium complete eDNA sampling and extraction kit. We evaluated each workflow under its respective deployment conditions, characterizing vertebrate assemblages using two mitochondrial 12S rRNA markers (MiBird and Tele02) and nanopore sequencing. Workflows were compared in terms of DNA concentration, read abundance, detected richness, community composition, perceived ease of use, and consumables costs.
3. Across all extracts and both markers, coffee filters paired with silica spin columns detected the most genera (58), including 17 not detected by any other workflow. By contrast, Passive-QuickExtract recovered the fewest distinct vertebrate DNA sequence variants (amplicon sequence variants, or ASVs). The two QuickExtract workflows received the highest overall usability scores, cost less than €7 per sample in collection and extraction consumables, and took approximately 15 min per extraction batch. We did not detect significant differences in community composition for either marker, although some taxa were detected by only one workflow. All workflows recovered dominant taxa such as mallard (*Anas platyrhynchos*), which was observed in the study area. Eurasian dipper (*Cinclus cinclus*), observed upstream, was detected only in Sylphium samples. Methods varied in their recovery of aquatic, semi-aquatic, and terrestrial vertebrates.
4. *Practical implication:* We demonstrate that low-tech eDNA workflows, each with distinct operational requirements and trade-offs, can recover vertebrate community signals while offering substantial gains in accessibility and affordability. Differences in sampling effort, including increased field collection time for some approaches, and susceptibility to cross-contamination warrant consideration when selecting workflows for specific monitoring objectives. These trade-offs can guide workflow selection for teaching and pilot eDNA monitoring, potentially expanding applications to participatory research (citizen science) and community-based biodiversity assessments.

## Introduction

Global biodiversity is in steep decline, with vertebrate populations vanishing at rates unprecedented in human history (Butchart et al., 2010; Capdevila et al., 2022). Effective conservation action depends on robust, long-term monitoring data to detect population trends, identify threats, and evaluate management interventions (Farley et al., 2018). Yet monitoring efforts remain unevenly distributed worldwide (Boakes et al., 2010; Feeley et al., 2017). Traditional survey methods including trapping, visual encounter surveys, netting, and electrofishing are often cost-prohibitive, logistically demanding, or require specialized training that limits their feasibility in remote or under-resourced settings (Thomsen et al., 2024). Consequently, there is a need for monitoring approaches that are accessible, affordable, and simple enough to be deployed by educators, citizen scientists, and local practitioners working with limited equipment and infrastructure (Olander et al., 2017).

Environmental DNA (eDNA) has emerged as a powerful tool for biodiversity monitoring, offering a non-invasive, highly sensitive approach to detecting vertebrate species from water, soil, or air samples (Deiner et al., 2017; Taberlet et al., 2018). Its relatively simple collection requirements have facilitated widespread uptake by community science groups, educators, and practitioners in resource-limited settings (Biggs et al., 2015; Larson et al., 2020). However, many established eDNA workflows still depend on specialized equipment, cold-chain logistics, or expensive commercial kits, limiting their accessibility for routine monitoring in under-resourced contexts (Hirsch et al., 2024, 2026; Iacaruso et al., 2026).

The integration of research and education represents a powerful but underutilized strategy in biodiversity monitoring. Community-based research has demonstrated its capacity to enhance environmental literacy, build scientific skills, and sustain public engagement with conservation (Bonney et al., 2009; Peter et al., 2019; Phillips et al., 2019). When embedded within formal or informal educational settings, participatory monitoring provides students with authentic research experiences that develop data literacy, field observation skills, and familiarity with molecular techniques (Ballard et al., 2017; Crall et al., 2013; Kitani et al., 2026). Environmental DNA approaches are particularly amenable to such integration, offering relatively accessible protocols that can be implemented in course-based settings while yielding data of genuine conservation value (Biggs et al., 2015; Deiner et al., 2017). Although community science has the potential to expand DNA-based biodiversity monitoring, its implementation remains limited, with opportunities to broaden participation in sample collection and other stages of the research process (Corrales et al., 2025; Ip et al., 2026). As biodiversity monitoring increasingly requires extensive spatial coverage and long-term datasets (Bálint et al., 2018; Kissling et al., 2018; White, 2019), participatory and community-based monitoring offers a scalable model that simultaneously advances scientific capacity and educational outcomes (McKinley et al., 2017; Pocock et al., 2018).

For educators, citizen scientists, and practitioners with limited training or infrastructure, choosing an eDNA workflow means weighing ease of use and cost against what it can detect (Baetscher et al., 2025; Ip et al., 2026; Smart et al., 2016). To characterize those trade-offs, we compared five vertebrate eDNA workflows deployed in an urban stream in Oulu, Finland, as part of a university research course. We paired two low-tech collection methods (gravity-driven coffee filtration and cotton-based passive eDNA samplers, or PEDS) with either standard silica spin-column extraction or simplified QuickExtract heat incubation. The commercially available Sylphium collection and extraction kits formed a fifth workflow and served as a benchmark which has been used in community-based eDNA monitoring (Madon et al., 2025; van den Heuvel-Greve et al., 2026; van der Lee et al., 2024). Neither method requires pumps or external power for field collection: coffee filtration uses a pour-over funnel and filter to process collected water, whereas PEDS collect eDNA passively once deployed. We assessed four outcomes: DNA recovery, vertebrate richness, community composition, and practical accessibility for educators, citizen scientists, and practitioners with limited training or infrastructure. The comparison was designed to identify trade-offs among workflows and to inform the choice of low-cost methods for education and community science.

## Materials and Methods

### Study area

This study was conducted during March 2026 in a small, urbanized stream in the Toppila district of Oulu, Finland (65°02’21.9” N, 25°25’33.2” E). The stream functions primarily as a thermal effluent channel for a local power plant, receiving heated water before discharging into the Oulujoki River delta and ultimately the Baltic Sea (**Fig. S1**). The lower reach, downstream of a culvert, is influenced by brackish Baltic seawater; otherwise, the flow regime is largely regulated by power plant and Oulujoki discharge outputs, with seasonal variation from snowmelt runoff. Water temperature at sampling was 2 °C, while ambient air temperatures were consistently below –10 °C; stream flow was < 1 m/s.

The stream banks are bordered by a narrow riparian fringe of mixed deciduous and coniferous trees, while the surrounding landscape is comprised of residential and industrial infrastructure. A notable source of non-point runoff enters via drainage from an open lot on the southern bank near the stream’s mouth, potentially introducing particulate and dissolved organic matter. Biota observed during sampling were characteristic of an urban waterway. Waterfowl, particularly mallards (*Anas platyrhynchos*), were abundant both upstream and downstream of the culvert, while a single Eurasian dipper (*Cinclus cinclus*) was observed foraging approximately 50 m upstream. Terrestrial avian taxa included hooded crows (*Corvus corone cornix*) and several small finch and tit species. In addition, we observed tracks of several mammal species, including domestic dogs (*Canis lupus familiaris*) and cats (*Felis catus*), as well as hare (*Lepus* spp.).

Two fixed sampling stations were established along the final 100 m of the stream, downstream of the culvert, to capture a longitudinal gradient: Station A (mid-reach) and Station B (mouth), located at the lowest accessible point where the stream transitions into the larger Oulujoki (**Fig. S1**).

### Sample collection

Waterborne eDNA was collected using two active filtration methods and one passive collection method (**Fig. 1**). The active methods used either syringe-driven filtration with the Sylphium complete eDNA sampling kit (cat. no. SYL009; Sylphium Molecular Ecology, Groningen, NL; 0.8 µm pore size) or gravity-driven filtration with an unbleached, conical size #4 pour-over coffee filter (ITS B.V., Apeldoorn, NL; weight: 56 g/m²). For passive collection, we loaded 55 mm diameter 100% cotton rounds (Kesko Oyj, Helsinki, FI) into passive eDNA samplers (PEDS), which have been used in short aquatic deployments (Nichols et al., 2025; Nichols & Marko, 2025; Vimond et al., 2026). At each of the two stations (A and B), six replicates were collected per location and collection method, yielding 36 samples total. Replicates were collected during a two day field trip (March 16–17, 2026) as part of the University of Oulu research course. While most replicates were completed on the first day, the longer filtration time for coffee filters necessitated a second day to finish all collections.

**Fig. 1.**
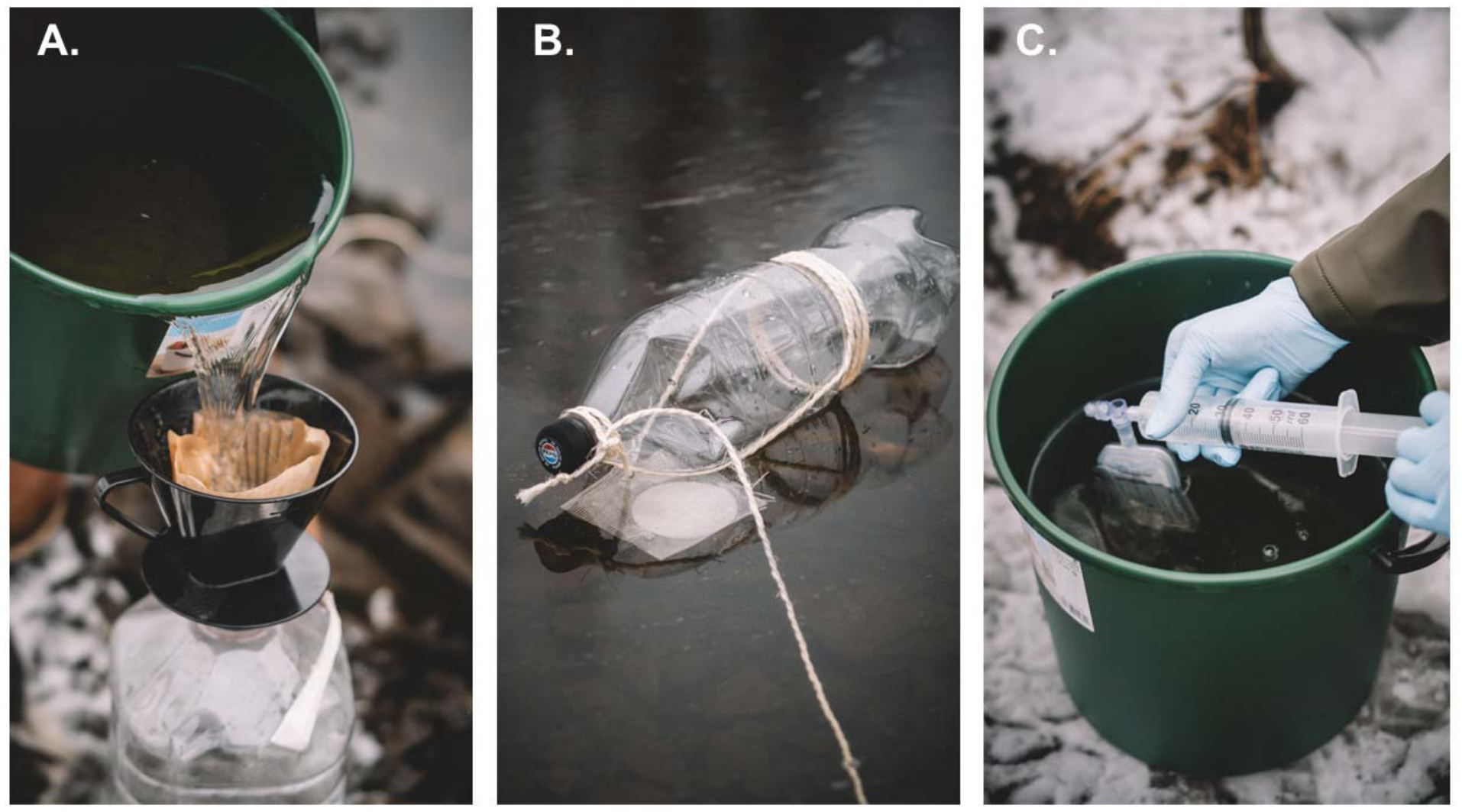
Environmental DNA collection methods tested for non-specialists: (A) pouring water over a coffee filter placed in a coffee filter funnel, (B) passive eDNA samplers (PEDS) constructed from a cotton pad and a nylon mesh casing attached to a weighted rope and a bottle as a surface marker, and (C) filtering of water with 60-ml syringe through the Sylphium eDNA dual filter capsules included in the complete eDNA sampling kit.

For the coffee-filter active method (n = 12), a 10-L aliquot of stream water from a dedicated bleach-decontaminated bucket (one per station) was gravity-filtered through a single filter with the aid of a cleaned coffee filter funnel (**Fig. 1A**). The filter was then folded, placed into a sealed plastic bag, and immediately stored on ice.

Passive sampling (n = 12) was conducted using PEDS constructed in the laboratory prior to field deployment. Each sampler consisted of a sterile cotton pad enclosed within a nylon mesh casing, secured with cable ties. Individual PEDS were pre-packaged in sterile bags to prevent contamination. During deployment, samplers were attached to a weighted rope with a surface marker float and submerged just below the surface (**Fig. 1B**) for up to 30 minutes. We limited passive deployments to 30 min to allow sufficient replication alongside active filtration during the course-based field campaign. Only one PEDS replicate was deployed per station at a time. Upon retrieval, PEDS were returned to their original bags and kept on ice.

For Sylphium active filtration (n = 12), water was first collected into a dedicated bleach-decontaminated 10-L polyethylene bucket (one per station). The provided 60-mL sterile Sylphium syringe was then used to draw 50 mL water and pass it through the enclosed filter capsule (**Fig. 1C**). Following the manufacturer’s protocol, the target volume was 2.5 L per sample (∼50 syringe pumps). However, due to high suspended particulate load, premature filter clogging occurred frequently; in these instances, the number of successful pumps was recorded. After filtration, each capsule was filled with 3 mL of Sylphium preservation solution. Coffee filters and PEDS were stored at −20 °C, whereas Sylphium filter capsules were kept at room temperature (per manufacturer’s specifications) for up to one week until DNA extraction.

Unused sampling devices were transported to and from the field in sealed packaging and subsequently processed as extraction blanks (see “*Contamination prevention*” below).

### DNA extraction

Extraction strategies for coffee filters and PEDS were compared using a standard silica spin-column-based protocol and a simple QuickExtract heat-incubation method, in which DNA is released to solution with chemical and heat treatment without removal of protein or cellular debris. Sylphium filters were processed separately using the manufacturer’s kit (see below).

Each coffee filter and PEDS membrane was cut into two equal halves; one half was extracted using QuickExtract DNA Extraction Solution (cat. no. QE0905T; Biosearch Technologies), and the other half using the E.Z.N.A.® Tissue DNA Kit (cat. no. D3396; Omega Bio-Tek, Norcross, GA, USA). For coffee filters, an approximately 2 × 6 cm strip was excised from the bottom of the conical filter and subsequently cut in half, yielding two 1 × 6 cm strips. PEDS membranes were similarly cut in half, where two approximately 1 × 6 cm strips were cut from each half of the cotton membranes (**Fig. S2**).

One half of the subsampled coffee filters and PEDS membranes were placed into 1.5-mL microcentrifuge tubes containing 300–500 µL of QuickExtract DNA Extraction Solution (volume adjusted to fully submerge the filter pieces). Tubes were incubated at 65 °C for 2 min, vortexed, incubated for a further 13 min at 65 °C and 2 min at 98 °C, and finally stored at −20 °C.

The remaining half of subsampled filters were extracted using the E.Z.N.A. ® Tissue DNA Kit according to manufacturer’s protocol, with slight modifications. In brief, 500 µL of TL Buffer and 62.5 µL of Proteinase K were added to each filter strip (versus the manufacturer’s standard 720 µL and 80 µL, respectively), and samples were incubated at 55 °C for 1 h with intermittent vortexing. Following incubation, 560 µL of the supernatant was transferred to a new tube, and all subsequent buffer volumes (BL Buffer, ethanol, and wash buffers) were scaled proportionally to this 560-µL starting volume. DNA was eluted in 50 µL of Elution Buffer, with a 2-min room-temperature incubation prior to centrifugation. The eluted DNA was stored at −20 °C.

Total eDNA was extracted from the Sylphium filter capsules using the companion environmental DNA isolation kit (cat. no. SYL002-100; Sylphium Molecular Ecology, Groningen, NL). Extraction followed the manufacturer’s standard protocol, with one minor deviation necessitated by the absence of a centrifuge rotor compatible with 15-mL tubes. Specifically, the phase separation step was performed using two 2-mL microcentrifuge tubes per sample, each containing 250 µL of S2 buffer following the manufacturer’s alternative protocol under this limitation. Following elution of the filter capsule, the sample liquid was divided equally between the two tubes, and the protocol was continued in parallel for both. After DNA isolation and dissolution of the DNA pellet, the two eluates were pooled into a single tube, yielding a final elution volume of 100 µL per sample, which was stored at −20 °C. Total DNA extract concentration was quantified (in ng/µL) using a Qubit fluorometer and dsDNA high-sensitivity detection kit (Thermofisher Scientific, Waltham, MA, USA).

### PCR

Vertebrate environmental DNA was amplified using two established primer sets targeting a ∼170 bp fragment of the mitochondrial 12S rRNA gene: MiBird and Tele02 (Taberlet et al., 2018; Ushio et al., 2018). MiBird was designed to target avian diversity and Tele02 fish diversity, although both primers also amplify other vertebrates (Macher et al., 2023, 2026). The primer choice was based on the expectation that most of the target species would be fishes or aquatic and semi-aquatic birds. All PCRs were performed using the Qiagen Multiplex PCR Master Mix (Qiagen, Hilden, Germany) in a total reaction volume of 20 µL, comprising 10 µL of mix, 0.4 µL each of forward and reverse primer (10 µM), 0.5 µL of bovine serum albumin (BSA; 20 mg/mL) as a PCR stabilizer, 4 µL of template DNA, and nuclease-free water. Each PCR run included a no-template control (NTC; nuclease-free water replacing template DNA) and extraction blank controls to monitor for contamination (see “*Contamination prevention*” below).

Thermal cycling conditions for each primer pair were as follows: initial denaturation for 10 min at 95 °C followed by 35 cycles of 95 °C for 30 s, annealing (63 °C for MiBird and 50 °C for Tele02) for 1 min, 72 °C for 45 s, with a final extension at 72 °C for 10 min. Following amplification, 4 µL of PCR products were resolved by electrophoresis on a 2 % (w/v) agarose gel stained with 3 µL Midori Green Safe DNA Stain (Nippon Genetics Europe, Düren, Germany) to confirm successful amplification and to assess fragment size distribution.

### Sequencing

Four nanopore libraries were prepared using the Native Barcoding Kit 96 V14 (cat. no. SQK-NBD114.96; Oxford Nanopore Technologies, Oxford, UK), as the total number of amplicons per marker exceeded the 96-barcode capacity of a single library. Two separate libraries were prepared for MiBird and two for Tele02. Extraction blank controls and PCR negatives were included separately for each primer to monitor overall contamination. All libraries were prepared according to the manufacturer’s protocol, with modifications to accommodate lower DNA input. First, 12.5 µL of PCR product was subjected to end-repair using the NEBNext® Ultra II End Prep Kit (New England Biolabs, cat. no. E7546). The reaction mixture consisted of 12.5 µL of PCR product, 1.75 µL of Ultra II End Prep Reaction Buffer, and 0.75 µL of Ultra II End Prep Enzyme Mix, in a total volume of 15 µL. Incubation times were extended to 30 min at 20 °C and 30 min at 65 °C to maximize end-repair efficiency. Native barcode ligation was then performed by combining 3.75 µL of end-repaired DNA with 1.25 µL of native barcodes (Oxford Nanopore Technologies) and 5 µL of Blunt/TA Ligase Master Mix (New England Biolabs, cat. no. M0367) in a total volume of 10 µL.

Following ligation, indexed samples were pooled, and the pooled library was purified using AMPure XP beads (Beckman Coulter, Brea, CA, USA) in a 1:1.5 sample-to-bead ratio. Sequencing adapters were ligated using the NEBNext® Quick Ligation Module (New England Biolabs, cat. no. E6056), consisting of 30 µL pooled indexed sample, 5 µL Native Adapter (Oxford Nanopore Technologies), 5 µL Quick T4 DNA Ligase, and 10 µL Quick Ligation Reaction 5x Buffer (New England Biolabs), followed by a second 1:1.5 bead cleanup. After elution in 10 µL of elution buffer, the final library was quantified using the Qubit dsDNA High Sensitivity Assay Kit (Thermo Fisher Scientific) and stored at −20 °C prior to sequencing. Sequencing was performed on the PromethION P2 Solo sequencing platform (Oxford Nanopore Technologies) according to the manufacturer’s instructions with libraries loaded in equimolar concentrations (ranging from 120-240 fmol).

### Contamination prevention

Immediately after filtration or deployment, we used nitrile gloves to place sample membranes into separate sealable plastic bags. In the laboratory, we decontaminated the bag exteriors and work surfaces with 10% bleach and flame-decontaminated forceps and surgical scissors before use. For each collection method, three unused filters per method accompanied the samples to and from the field in sealed packaging. These blanks did not undergo field filtration or deployment and were only opened in the laboratory for processing alongside the field samples as extraction blanks. Blank coffee filters and PEDS were rehydrated with approximately 3 mL of nuclease-free water. We also processed PCR negatives (n = 3 per marker) alongside biological samples to monitor contamination at amplification and downstream steps.

In keeping with our aim to evaluate methods accessible to non specialists, DNA extractions and library preparations were conducted in a standard teaching molecular biology laboratory, rather than a dedicated clean room facility. This decision reflects the typical infrastructure available in educational and community settings, while potentially introducing greater contamination risk than is standard in eDNA research. The teaching laboratory was, however, physically separated from PCR and post-PCR laboratories.

### Bioinformatics

The raw sequencing reads were basecalled and demultiplexed using Dorado version 2.1.2 with the super accuracy (SUP) mode. Resulting demultiplexed sequences were processed using the APSCALE pipeline (Buchner et al., 2022) for nanopore data with a minimum quality threshold of Q = 20, amplicon sequence variant (ASV) clustering, minimum read threshold = 1, expected amplicon lengths of 50–500 bp, and all other settings at default values. Taxonomic assignment was performed using APSCALE megablast against the Midori2 curated 12S reference database (Leray et al., 2022). Genus- and species-level assignments were then manually curated against the Global Biodiversity Information Facility (GBIF.org, 2026), retaining the lowest taxonomic ranking confirmed in North Ostrobothnia, Finland. Resulting vertebrate ASV tables were decontaminated based on read prevalence patterns in negative controls using microDecon (McKnight et al., 2019) in R version 4.5.0 (R Development Core Team, 2026), which estimates and subtracts contaminant reads based on their distribution in negative controls. MicroDecon was used to reduce the contribution of contaminant sequences; however, it assumes consistency of contaminant contributions across samples and controls, which may not hold uniformly across pipelines, batches, or contamination sources. To further evaluate potential contamination, ASVs detected in negative controls were examined in the original, non-decontaminated ASV table to assess (1) their taxonomic identities, (2) their occurrence across different control types (extraction blanks versus PCR negatives), providing an indication of potential contamination sources, and (3) their read abundances in negative controls relative to biological samples. ASVs detected in negative controls were not automatically excluded from biological samples, as their occurrence in controls alone does not establish that their detection in environmental samples is attributable to contamination. Before ecological analyses, we excluded ASVs that could not be assigned to a phylum, ASVs assigned to humans, and Peruvian spinetail (*Synallaxis*) ASVs classified as likely laboratory contaminants (see “Results, Contamination”).

### Data analysis

The 36 environmental field samples yielded 60 extracts, with 12 extracts per workflow. Each coffee filter and passive sampler contributed two paired extracts: one processed with a silica spin column (Coffee-Column or Passive-Column) and one with QuickExtract (Coffee-QuickExtract or Passive-QuickExtract). Each Sylphium filter contributed one extract processed with the companion isolation kit (Sylphium-Sylphium). To account for this structure, all models included a random intercept for filter ID, with paired extracts modeled as a random block and Sylphium samples as singleton blocks. All statistical analyses were performed in R.

DNA concentration per extract was log10-transformed and fit using a linear mixed-effects model (LMM, *lme4* in R; Bates et al., 2014) with processing pipeline as a fixed effect and filter ID as a random intercept. The proportion of APSCALE-processed reads retained following taxonomic filtering (reads not classified to Finnish Vertebrata) and decontamination was modeled with a beta-binomial generalized linear mixed-effects model (*glmmTMB*; Brooks et al., 2017), using the number of retained reads per extract per marker as the response. Observed vertebrate ASV richness per extract per marker was modeled using a negative binomial generalized linear mixed-effects model, with processing pipeline and marker as a fixed effect and filter ID as a random intercept. Marker identity was tested as a fixed effect in each model (excepting DNA concentration as an extract-level measurement) and retained only where it significantly improved fit. Main effects of processing pipeline were assessed by likelihood-ratio tests against a null model containing only the random effect with Type II Wald χ² tests (Fox, 2002). Post-hoc pairwise comparisons used Tukey-adjusted contrasts via *emmeans* (Lenth, 2016), and compact letter displays were generated using *multcomp* (Hothorn et al., 2008), which uses Sidak-adjusted confidence intervals for letter groupings. Both adjustments control family-wise error at α = 0.05. Estimated marginal means were back-transformed to their respective original response scales for presentation.

We used incidence-based rarefaction and extrapolation in *iNEXT* (Hsieh et al., 2016) to answer how many distinct vertebrate ASVs or genera would each workflow be expected to detect at the same level of sampling completeness (i.e., sample coverage). We pooled detections from both markers, recorded presence or absence in each extract, and treated each extract as one sampling unit for its respective workflow. Using Hill number q = 0, we counted each distinct ASV or genus equally, regardless of read abundance. We compared ASV richness at 65% sample coverage to put workflows on a common completeness scale while limiting the need for extrapolation (Chao et al., 2014; Chao & Jost, 2012; Hsieh et al., 2016). However, we also report ASV richness extrapolated to 95% sample coverage as an estimate of saturating richness per workflow.

For multivariate community analyses, we analyzed each genetic marker (MiBird and Tele02) separately. After decontamination and taxonomic filtering, we excluded samples with no retained ASV reads and removed ASVs with no reads across the remaining samples (**Table S1**). We recorded each ASV as present or absent in each remaining sample and calculated pairwise Jaccard dissimilarities from the resulting presence–absence matrix using the *vegan* R package (Dixon, 2003; Oksanen et al., 2013). To test the effect of processing pipelines on community dissimilarity, we used permutational analysis of multivariate dispersion (PERMDISP) and permutational analysis of variance (PERMANOVA; 9999 permutations). Patterns were visualized using non-metric multidimensional scaling (NMDS; k = 2, 1000 iterations). Overlapping detections among pipelines were visualized with UpSet plots, generated using the *UpSetR* package (Conway et al., 2017). All remaining figures were produced using *ggplot2* (Wickham, 2011) in R.

### Method utility

The above pipelines were designed and implemented during the Genomics in Biodiversity Research course at the University of Oulu, with contributions from six biology students (with varying experience in molecular biology) and five staff researcher eDNA specialists. To support student exploration of the data without requiring extensive coding experience, we developed custom R Shiny applications that provide a web-based interface for standard ecological R functions (e.g., *microDecon*, *iNEXT*, *vegan*). These apps were implemented during the course to allow students to visualize and interpret results interactively (see “Data Availability”). However, all analyses presented here were independently performed in R using the methods described above.

Following the course, an online survey was administered to participants to evaluate perceived simplicity across field and laboratory workflows. Responses were recorded on a 1-10 anchored scale (1 = lowest rank, 10 = highest rank), and mean scores were calculated across all respondents (n = 8).

## Results

The 36 field samples yielded 60 extracts across five workflows. Each coffee filter and passive sampler contributed paired subsamples, one processed with a silica spin column and the other with QuickExtract. Each Sylphium filter was processed with the companion extraction kit. This yielded 12 extracts per workflow: Coffee-Column, Coffee-QuickExtract, Passive-Column, Passive-QuickExtract, and Sylphium-Sylphium.

### DNA recovery

Workflow choice significantly affected DNA concentration per extract (likelihood-ratio test: χ² = 40.2, df = 4, p < 0.001; **Fig. 2A**). Concentrations separated into two groups: Coffee workflows (Column and QuickExtract) and Sylphium yielded significantly more DNA than Passive workflows (Tukey-adjusted p ≤ 0.05; **Table S2**). Extraction method did not affect yield within either filtration type (Coffee: p = 0.43; Passive: p = 0.10); both Coffee workflows and Sylphium yielded more DNA than both Passive workflows.

**Fig. 2.**
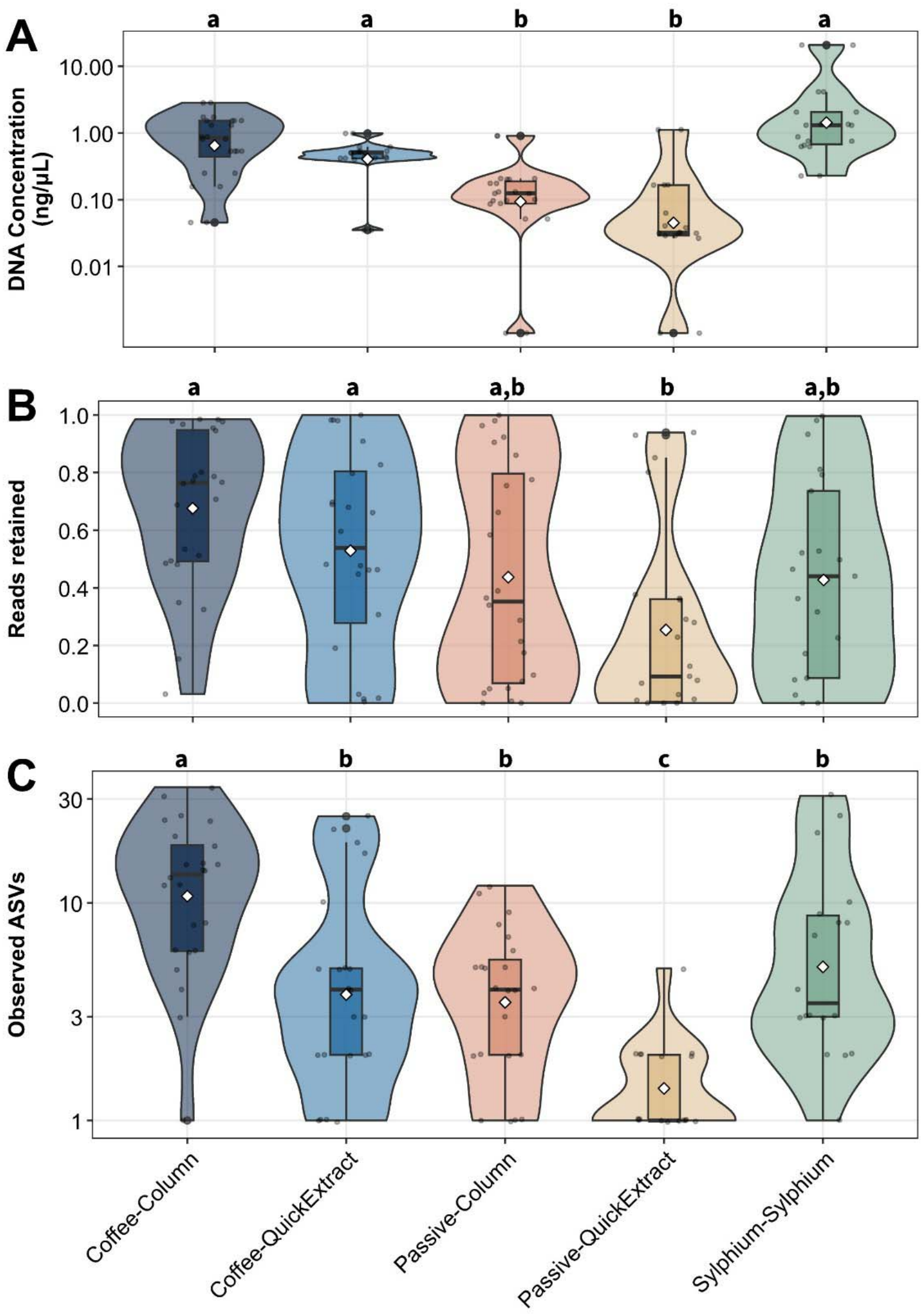
Workflow comparisons for (A) total extracted DNA concentration (ng/μL), (B) the proportion of reads retained after bioinformatic processing for each extract and marker, and (C) observed vertebrate amplicon sequence variant (ASV) richness per extract and marker. Pipelines sharing a letter were not significantly different at α = 0.05; shared letters do not establish equivalence. Letter groupings use Sidak-adjusted confidence intervals. Boxplots show medians and interquartile ranges, violins show the distributions, and white diamonds mark means.

The proportion of APSCALE-processed reads retained after taxonomic filtering and decontamination (per extract × marker; **Table S3**) differed among treatments (beta-binomial GLMM; LRT χ² = 21.6, df = 4, p < 0.001; **Fig. 2B**). Retention was highest for Coffee-Column and lowest for Passive-QuickExtract. Both Coffee workflows retained more reads than Passive-QuickExtract (Coffee-Column: odds ratio = 5.83, p < 0.001; Coffee-QuickExtract: odds ratio = 3.91, p = 0.005; **Table S2**). No other pairwise contrasts were significant, though Passive-Column trended higher than Passive-QuickExtract (p = 0.084).

There were significant differences among observed vertebrate ASVs detected across workflows (likelihood-ratio test: χ² = 75.3, df = 4, p < 0.001) and between markers (χ² = 41.2, df = 1, p < 0.001; **Fig. 2C**). Coffee-Column yielded the highest observed ASV richness per extract and marker, which was significantly greater than every other workflow (all pairwise Tukey-adjusted p ≤ 0.004; **Table S2**). Tele02 recovered roughly twice as many ASVs per extract as MiBird. For both coffee filters and passive samplers, column extraction yielded approximately two to four times as many ASVs per extract and marker as QuickExtract.

### Richness

Coffee-Column detected the most genera (58) when detections were pooled across all its extracts and both markers (**Fig. 3**). Across all five workflows, we detected 70 distinct genera; 17 of those (∼24%) were detected only by Coffee-Column, which recovered about 83% of the study-wide total. The two passive workflows detected the fewest genera.

**Fig. 3.**
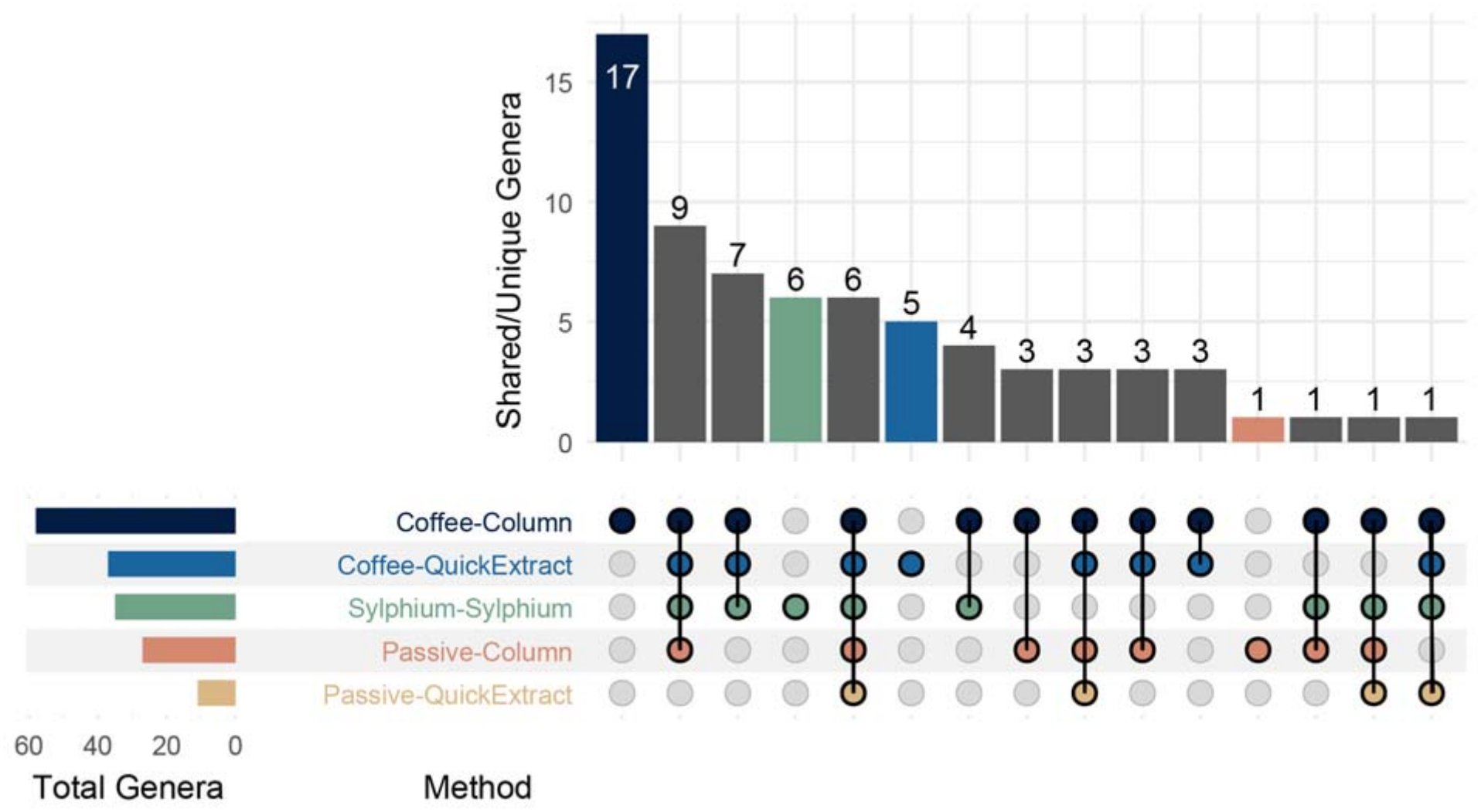
Overlap of detected genera among processing pipelines. The left bar chart shows the total number of genera detected by each pipeline (pooled markers and extracts). The bottom dot matrix indicates membership: each vertical column represents a unique combination of pipelines (Coffee-Column, Coffee-QuickExtract, Sylphium-Sylphium, Passive-Column, Passive-QuickExtract); filled dots indicate which pipelines contribute to that combination. The top bar chart shows the number of genera in each combination.

Both markers targeting 12S vertebrate assemblages detected a large proportion of shared genera: 38 of the 70 distinct genera (54%) were recovered by both MiBird and Tele02, while Tele02 and MiBird uniquely detected 22 and 10 genera, respectively (**Fig. S3**). Tele02 therefore detected more than twice as many unique genera as MiBird, consistent with its higher overall detected richness. Taxonomic resolution was high regardless of marker, with 91% of the 70 genera including a species-level assignment.

Across both markers, Coffee-Column had the highest observed ASV richness (148 distinct ASVs) and estimated sample coverage (77%), while Passive-QuickExtract had the lowest (20 ASVs and 38% coverage; **Table 1**; **Fig. 4A–B**). For Passive-QuickExtract, the estimate at 65% coverage therefore required extrapolation beyond its observed sampling effort. In the separate genus-level analysis, Coffee-Column had the highest observed richness and the highest richness estimates in both the coverage-based and sample-size-based curves (**Fig. 4C–D**).

**Fig. 4.**
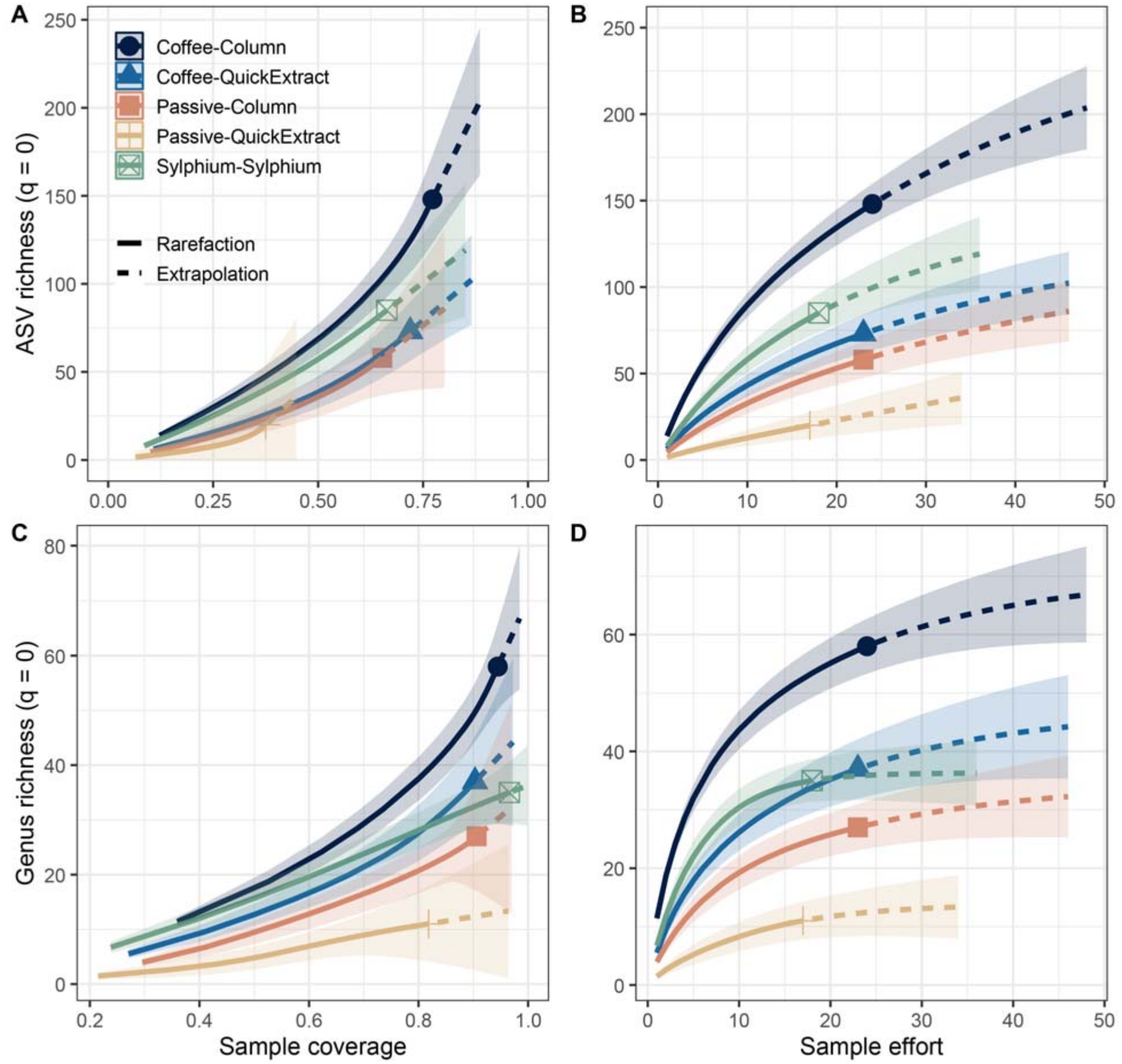
Observed and estimated richness by workflow, pooling both markers. Panels A and B show vertebrate amplicon sequence variant (ASV) richness; panels C and D show genus richness. Points show the observed counts at the number of extracts or sample coverage achieved. Solid lines show rarefied richness at fewer extracts or lower coverage; dashed lines show extrapolated richness beyond the observed number of extracts or coverage. Shaded bands represent 95% confidence intervals for the estimates.

**Table 1.** Observed and estimated vertebrate amplicon sequence variant (ASV) richness by workflow, pooling all extracts and both markers. Pooled observed richness is the number of distinct ASVs detected. Sample coverage is an estimate of sampling completeness. Richness estimates are shown with standard errors where applicable.

| **Pipeline** | **Sample coverage** | **Observed ASVs across extracts** | **Estimated ASVs at 65% coverage** | **Extrapolated ASVs at 95% coverage** |
|---|---|---|---|---|
| Coffee-Column | 0.77 | 148 | 100 ± 14 | 256 ± 30 |
| Coffee-QuickExtract | 0.72 | 73 | 61 ± 9 | 129 ± 26 |
| Passive-Column | 0.65 | 55 | 55 | 110 ± 27 |
| Passive-QuickExtract | 0.38 | 20 | 80 ± 80* | 156 ± 68 |
| Sylphium-Sylphium | 0.67 | 85 | 82 ± 13 | 146 ± 24 |

\*Note: For Passive-QuickExtract, the richness estimate at 65% sample coverage was extrapolated beyond the observed coverage of 38%.

### Community composition

After excluding extracts with no retained vertebrate ASV reads for the relevant marker, the community composition analyses included 50 of 60 extracts for MiBird and 52 of 60 for Tele02 (**Table S1**). Permutational analysis of variance (PERMANOVA) on Jaccard dissimilarities did not detect significant differences in vertebrate community composition among workflows for either MiBird (F□,□□ = 1.33, R² = 0.11, p = 0.11; **Fig. 5A**) or Tele02 (F□,□□ = 1.16, R² = 0.09, p = 0.13; **Fig. 5B**). Tests for homogeneity of dispersion likewise did not detect differences in multivariate dispersion for either marker (MiBird: F□,□□ = 1.50, p = 0.22; Tele02: F□,□□ = 0.85, p = 0.50).

**Fig. 5.**
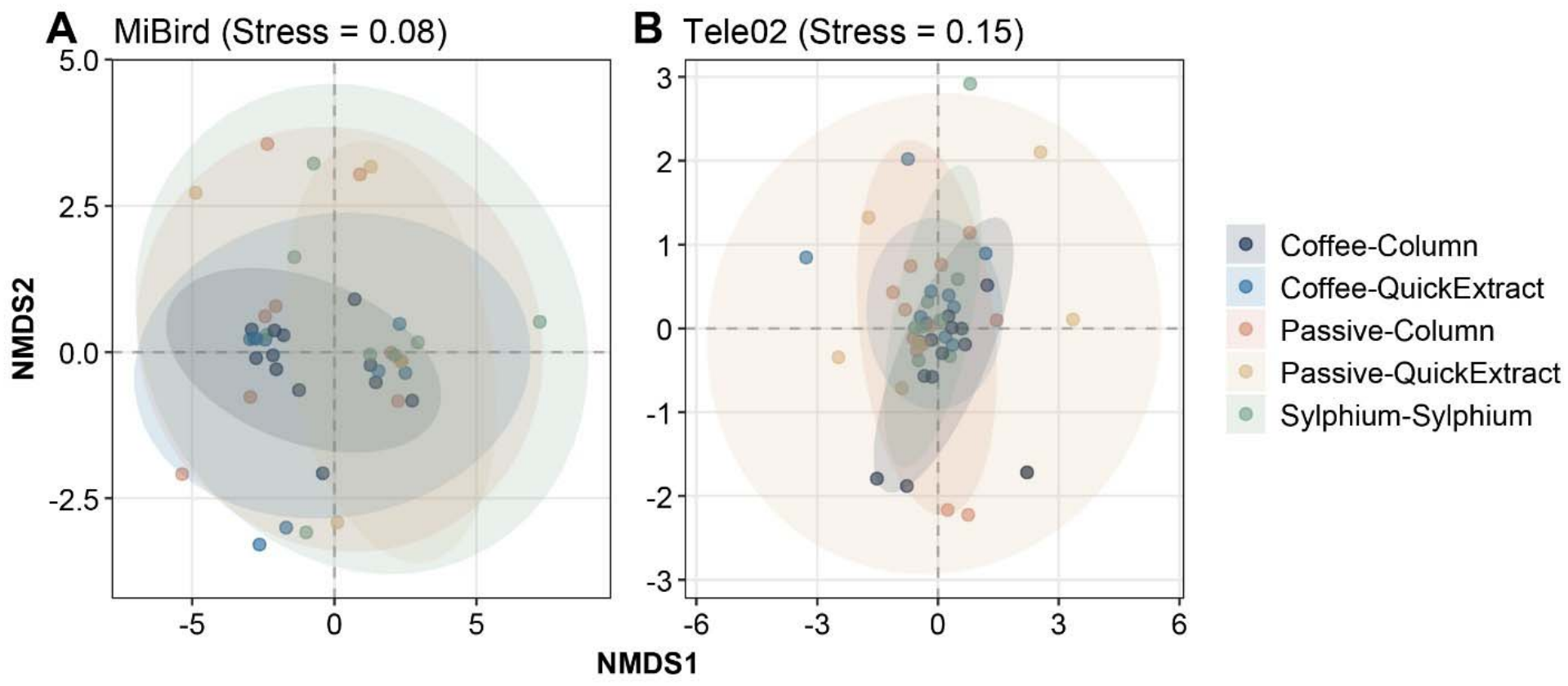
Non-metric multidimensional scaling of Jaccard pairwise dissimilarities calculated on binarized read counts, with samples grouped by pipeline for each metabarcoding marker: (A) MiBird and (B) Tele02. Points represent individual extracts with at least one retained vertebrate ASV read for the marker shown and ellipses represent the 95% confidence intervals around centroids.

### Taxa detected

Both vertebrate markers recovered the estimated majority (> 75%) of assemblage ASVs (**Fig. S4**). Across all samples, we detected 82 ASVs (48 genera) with MiBird and 124 ASVs (60 genera) with Tele02, including six species requiring monitoring or strict protection under the Birds and Habitats Directives and six invasive alien species (IAS) listed under EU or Finnish national regulations (**Table S4**). The Coffee-Column pipeline detected the largest proportion of unique taxa, spanning aquatic (e.g., *Barbatula*), semi-aquatic (e.g., *Lutra*), and terrestrial (e.g., *Meles*) genera (**Fig. 3**; **Table S4**). Sylphium-Sylphium likewise detected unique aquatic (*Alpinocottus*), semi-aquatic (*Cinclus*, *Ondatra*), and terrestrial (*Alces*, *Bubo*, *Capreolus*) taxa (**Fig. S5**). Tele02 resolved 20 fish species (including the jawless brook lamprey, *Lampetra planeri*), 11 birds, and 25 mammals, versus seven fish, eight birds, and 16 mammals for MiBird (excluding humans).

Mallards were frequently observed in the study area, and all five workflows recovered reads assigned to *Anas* (**Fig. S5**). Reads assigned to *Lepus*, for which tracks were observed along the stream, were recovered by all workflows except Passive-QuickExtract. Neither passive workflow recovered reads assigned to *Corvus*, although hooded crows were observed during fieldwork. The Eurasian dipper (*Cinclus cinclus*) was observed upstream, and its eDNA was detected only with Sylphium-Sylphium (**Table S4**). We also recovered eDNA from domestic taxa such as chicken (*Gallus gallus*), turkey (*Meleagris gallopavo*), cattle (*Bos taurus*), sheep (*Ovis aries*), cat (*Felix catus*) and horse (*Equus caballus*). Wolf (*Canis lupus*) and dog (*C. lupus familiaris*) as well as domestic pigs and wild boars (*Sus scrofa*) cannot be reliably differentiated with the markers we employed. However, we observed domestic dogs in the vicinity of the sampling sites, and wild boar is exceedingly rare in North Ostrobothnia (FinBIF, 2026). We detected eDNA from several non-indigenous taxa, including rainbow trout (*Oncorhynchus mykiss*), brook trout (*Salvelinus fontinalis*), Canadian beaver (*Castor canadensis*), muskrat (*Ondatra zibethicus*), and brown rat (*Rattus norvegicus*).

### Contamination

The most frequently detected genera among sequences present in negative controls included mallard (*Anas*), human (*Homo*), and Eurasian minnow (*Phoxinus*; **Fig. S6-S7**). Mallard was detected in all extraction blanks and PCR negatives (100% of each control type), but was also detected in 98% of biological samples. Human DNA was detected in 83% of both extraction blanks and PCR negatives, compared with 89% of biological samples; while difficult to trace the exact source of human DNA, it likely reflects a mix of contamination and genuine recovery from an urbanized waterway. Eurasian minnow was detected in 78% of extraction blanks, compared with 36% of biological samples. Control sample contaminants did not necessarily correspond to higher detection frequency in controls than in biological samples (**Fig. S7**). We identified reads assigned to the family Funariidae (which is not known to be present in Finland) in one biological sample. In separate work in the same laboratory, a student had processed tissue material from Peruvian spinetail (*Synallaxis*), a member of this family. We therefore treated the spinetail reads as likely laboratory contamination and excluded the corresponding ASVs from ecological analyses, together with human ASVs and those that could not be assigned to a phylum. Overall, contaminant vertebrate read abundances were lowest among Sylphium samples (**Fig. S8**).

### Method utility

Passive-QuickExtract and Coffee-QuickExtract received the highest total usability scores across all categories (sample setup, handling, collection time, storage, post-processing, and perceived contamination potential; **Table 2**). Within the coffee filter workflows, QuickExtract reduced the extraction time from approximately 180 to 15 min per batch and collection-and-extraction consumables costs from €10.65 to €6.89 per sample. Both workflows used the same field collection procedure, which took approximately an hour per sample. Sylphium had the shortest average collection duration (14 min, although clogging occurred frequently) and the highest consumables cost (€18.63 per sample).

**Table 2.** Perceived usability and measured performance of five eDNA workflows. Eight course participants rated six usability categories on a 1–10 scale (with 10 being the ideal scenario for each category); total scores are sums of the category means. Water volume (L per sample) is reported for active filtration only. Field collection duration is reported in minutes per sample, with means ± standard errors shown where applicable for water volume and collection duration from 12 replicates per workflow. Extraction duration is approximate and reported in minutes per batch. Consumables costs cover field collection and DNA extraction per extract.

| **Pipeline** | **User Impressions** |  |  |  |  |  |  | **Measured Performance** |  |  |  |
|  | **Setup** | **Handling** | **Time** | **Storage** | **Processing** | **Contamination** | **Total Score** | **Water Volume (L per sample)** | **Sample Duration (min per sample)** | **Extraction Duration (min per batch)** | **Cost (per extract)** |
|---|---|---|---|---|---|---|---|---|---|---|---|
| Coffee-Column | 7.7 | 7.6 | 4.0 | 7.4 | 6.6 | 4.6 | **37.9** | 10 | 62 ± 3 | ~180 | €10.65 |
| Coffee-QuickExtract | 8.9 | 8.9 | 6.2 | 7.5 | 7.7 | 4.7 | **43.9** | 10 | 62 ± 3 | ~15 | €6.89 |
| Passive-Column | 7.3 | 7.9 | 6.1 | 7.5 | 6.8 | 5.3 | **40.9** | N/A | 24 ± 2 | ~180 | €10.40 |
| Passive-QuickExtract | 8.4 | 9.1 | 8.3 | 7.6 | 7.9 | 5.3 | **46.6** | N/A | 24 ± 2 | ~15 | €6.64 |
| Sylphium-Sylphium | 6.8 | 6.2 | 5.3 | 9.3 | 7.6 | 6 | **41.2** | 1.8 ± 0.1 | 14 ± 0.5 | ~120 | €18.63 |

## Discussion

In our comparisons from a shallow, coastal urban stream, we found consistent trade-offs among eDNA methods for vertebrate monitoring in educational and community settings. Overall, Coffee-Column yielded the greatest richness. Using QuickExtract with the same coffee-filter collection method reduced extraction time and consumables costs, but did not shorten field collection. Sylphium had the shortest average collection time (although its filters frequently clogged) and the highest consumables cost. Our results demonstrate that low-cost, low-tech workflows can detect diverse vertebrate assemblages from water samples, including species of conservation and management concern, allowing method choice to be guided by practical considerations and trade-offs in taxon detection per unit effort.

### DNA recovery

The volume of water processed and the characteristics of the filter materials differed among methods, both of which can influence DNA recovery and the composition of eDNA communities. For instance, smaller membrane pore sizes can retain fine particulate and microbial material, whereas larger pores may preferentially capture larger DNA-bearing particles, including vertebrate-derived material (Jo et al., 2020; Kumar et al., 2022; Turner et al., 2014). The larger water volume processed by the coffee-filter workflow (10 L) may have contributed to its greater vertebrate richness. However, recovery is also influenced by filter material and extraction procedures, including the amount of filter material processed. The highest estimated DNA concentrations were observed for Sylphium-Sylphium and Coffee-Column, which did not significantly differ from one another. Both yielded greater concentrations than the two Passive workflows. The high DNA concentration from Sylphium is consistent with its smaller pore size (0.8 µm, compared with > 10 µm for coffee filters and cotton) and extraction from the entire membrane surface, whereas the other filter-based workflows used only a portion of the filter material. Although extracting entire coffee filters or passive sampling substrates could potentially increase total DNA concentration, our protocols prioritized simplicity and accessibility over maximizing DNA recovery. Notably, Coffee-Column and Coffee-QuickExtract did not differ significantly in DNA concentration, yet Coffee-Column yielded significantly greater ASV richness, demonstrating that although the coffee-filter material and sampling workflow supported comparable overall DNA recovery, the extraction procedure influenced the subsequent recovery and detection of vertebrate taxa. Total DNA concentration therefore does not necessarily reflect the amount of target DNA available for vertebrate metabarcoding.

Coffee-Column had the highest pooled observed vertebrate ASV richness (148 distinct ASVs across its extracts and both markers) and the highest sample coverage (77%). Its rarefied richness also remained highest when workflows were compared with fewer extracts (**Fig. 4**), indicating that workflow selection influences how much biodiversity is captured for a given sampling and processing effort. Passive-QuickExtract reached 38% coverage, so its estimate at 65% coverage required extrapolation and was highly uncertain (**Table 1**) and consequently we cannot definitively establish whether collecting more passive samples could close the observed richness gap within the same field time or budget.

Our objective was to evaluate vertebrate eDNA recovery using operational workflows under their intended deployment conditions, rather than to isolate the effects of individual methodological components under standardized conditions. Accordingly, the use of different materials for active and passive sampling limits direct comparability between these approaches. We used cotton pad-based PEDS for passive collection, whereas coffee filters were used exclusively for simplified active filtration. Cotton pads were selected based on their porous fibrous structure and established use in short-duration passive eDNA collection (Nichols et al., 2025; Nichols & Marko, 2025; Vimond et al., 2026). Nevertheless, recent work has demonstrated that coffee filters can also be used for passive eDNA collection, including in flowing waters when supported by a wire-mesh holder (Mlinarec et al., 2025; Werner et al., 2026). An investigation of materials across sampling formats (considering DNA recovery, taxonomic detection, substrate integrity, and deployment requirements) under different environmental conditions may be useful for maximizing detections in various other aquatic habitats.

### Community composition and detected taxa

Among extracts with retained vertebrate reads (**Table S1**), we did not detect significant differences in community composition among workflows for either marker. Yet, workflows are not necessarily interchangeable, particularly for comprehensive inventories, as some taxa were detected by only one workflow. Coffee-Column recovered several crepuscular or nocturnal mammals (e.g., *Lutra*, *Castor*, *Vulpes*, and *Meles*) unlikely to be directly observed during daytime sampling, and Sylphium alone detected the Eurasian dipper (*Cinclus cinclus*, which was observed diving upstream) together with several taxa that were not confirmed in the field but are ecologically plausible at the site: muskrat (*Ondatra zibethicus*, an IAS), roe deer (*Capreolus capreolus*), moose (*Alces alces*), and the Eurasian eagle-owl (*Bubo bubo*; **Table S4**), a species listed under the EU Birds Directive. Notably, the dipper was recovered only by the Tele02 marker and only in Sylphium samples; the bird-targeted MiBird marker did not detect it, suggesting that marker and workflow choice interact in determining which taxa are recovered. Differences in DNA availability, capture, or recovery could explain these workflow-specific detections (e.g., Barnes et al., 2014). For qualitative assessments (e.g., targeted presence surveys), these workflow-specific detections can inform method choice; for broader inventories, they demonstrate that workflows can differ in both the number and identities of taxa they recover.

The complementary detection profiles of the MiBird and Tele02 primers highlight the value of using multiple markers in vertebrate eDNA studies (Mena et al., 2021). Tele02 recovered a broader range of fishes, mammals, and birds, demonstrating greater vertebrate detection than MiBird (although MiBird uniquely detected some bird taxa; **Table S4**), consistent with previous comparisons of these primer sets (Macher et al., 2023, 2026). For general vertebrate biomonitoring, Tele02 may be the preferred single-marker option when resources are limited, while the combined use of both markers provides broader taxonomic coverage and a more complete representation of the vertebrate assemblage. For studies with a specific taxonomic focus, primer choice may be tailored accordingly. Furthermore, archived eDNA samples can be re-analyzed to target different taxa without the need for additional field sampling (Dysthe et al., 2018).

The detection of domestic species (e.g., chicken, turkey, cattle, sheep, cat, horse, and dogs) raises important considerations for eDNA monitoring in human-impacted landscapes. DNA from domestic animals may enter waterways through multiple pathways, including agricultural runoff, human waste, or even laboratory reagents (Leonard et al., 2007). While some detections (e.g., dog) likely reflect local sources, others may originate from upstream agricultural activities or human-mediated transport. Crucially, the 12S fragment used in this study cannot distinguish between several domestic species and their wild counterparts, including wolf/dog, wild boar/domestic pig, duck (*Anas platyrhynchos*), and greylag goose/domestic goose (*Anser anser*), which obfuscates detection inferences where both forms may occur. Thus, the source of eDNA in human-modified landscapes should be critically considered, particularly where threatened or protected species co-occur with domestic relatives.

We detected eDNA assigned to several non-native species, including Canadian beaver, muskrat, rainbow trout, and brook trout, as well as native species listed under the EU Birds and Habitats Directives (**Table S4**). These detections can help prioritize follow-up surveys, but they do not necessarily confirm local occurrence or establish that the workflows meet regulatory monitoring requirements. Furthermore, sand goby (*Pomatoschistus minutus*), seals (*Pusa* spp.), and Atlantic cod (*Gadus morhua*) are recorded in the Baltic Sea off the coast of Oulu, but not in riverine ecosystems. While some unexpected species may reflect occasional saline intrusions or long-distance transport via the Oulujoki River (e.g., moose: *Alces alces*), others could result from primer biases (Krehenwinkel et al., 2017; Shaffer et al., 2026; Sipos et al., 2010), sequence database mis-assignment (Chorlton, 2024), or contamination (Hutchins et al., 2021; Sepulveda et al., 2020). We employed robust bioinformatic filtering, negative controls, and where possible, complementary observations from global databases to evaluate eDNA detections, particularly for species with disjunct or improbable distributions. Despite these unexpected assignments, the overall assemblage was consistent with an urban site surrounded by boreal forest.

### Contamination

The detection of vertebrate ASVs in negative controls highlights the importance of contamination prevention and quality assurance in eDNA workflows (Fierer et al., 2025; Goldberg et al., 2016; Sepulveda et al., 2020), particularly when implemented outside dedicated clean-room laboratory facilities. The occurrence of taxa in negative controls does not, however, establish that the corresponding field detections are false. Mallard reads occurred in both types of negative controls, but field observations independently confirmed mallard occurrence in the study area. Eurasian minnow was more prevalent in extraction blanks than in field samples, warranting greater caution when interpreting those detections. Control samples were not directly exposed during field sampling and therefore suggest contamination during laboratory processing; samples were processed in a teaching laboratory without a clean room, fume hood, or UV treatment, reflecting the study’s implementation by non-specialists as part of the accessible workflow we set out to test. Direct handling of filter membranes in the coffee and passive workflows likely introduces greater opportunity for contamination than an enclosed capsule such as Sylphium (**Fig. S8**). The trade-off between accessibility and contamination risk should be critically weighed when adopting simplified methods. For detections that could inform management, we recommend examining read abundance and recurrence across individual field samples and controls and seeking independent confirmation before inferring local occurrence.

We used microDecon to estimate and subtract contaminant read contributions based on their distribution in negative controls (McKnight et al., 2019). However, this approach cannot independently establish the environmental origin of remaining reads or distinguish contamination introduced during sample processing from sequencing-associated artifacts. In particular, barcode crosstalk has recently been demonstrated in multiplexed Oxford Nanopore sequencing, including negative controls (Dai et al., 2026; Scharf et al., 2026). Such crosstalk likely contributed to the control-associated sequences observed here, although its contribution cannot be established retrospectively from taxonomic distributions. Some uncertainty regarding the origin of individual sequences remains even after decontamination.

Making eDNA collection and extraction accessible does not ensure reliable biodiversity monitoring. Appropriate contamination prevention, negative-control implementation, and downstream quality assurance remain essential components of any workflow (Fierer et al., 2025; Goldberg et al., 2016; Sepulveda et al., 2020), and may present greater challenges for non-specialists than the collection and processing of environmental samples themselves. In a study utilizing single-species qPCR detections conducted by high-schoolers, students’ performance on negative controls was comparable to that of trained researchers, though students performed worse on positive controls (Tøttrup et al., 2021). Hence, experience in molecular biology laboratory work must also be considered. While access to dedicated clean laboratories for sample processing and user experience in sterile working practices reduce the risk of contamination (Goldberg et al., 2016; Murray et al., 2015), molecular capacity and infrastructure varies widely among practitioners (Hirsch et al., 2024, 2026; Shen et al., 2024). In an educational setting, contaminants provided a valuable learning opportunity to reflect with students on workflow steps, potential point sources, and future prevention. Our results demonstrate the potential of accessible methods to generate useful vertebrate eDNA data, but their application in routine biodiversity monitoring will require continued attention to quality assurance requirements (e.g., Hunter et al., 2026).

### Method utility

There were substantial perceived tradeoffs among the tested pipelines. The

Coffee-Column workflow, while recovering the greatest number of unique vertebrate taxa, received the lowest user ratings across multiple categories, including sampling time, storage, post-processing, and perceived contamination risk (**Table 2**). The extended filtration and extraction times associated with processing large water volumes (10 L) contributed to lower ratings. Participants also expressed concerns about the potential for accidental contamination during field filtration, particularly the risk of knocking over the coffee-filter funnel, although no such incidents occurred during the study. These concerns nevertheless highlight practical considerations that may influence user confidence and willingness to adopt a workflow. In contrast, Passive-QuickExtract and Coffee-QuickExtract received the two highest total usability scores and were among the most cost-effective workflows (< €7 per sample), with rapid extraction protocols (∼15 min). Although the usability assessment included respondents with varying levels of molecular-biology experience, the relatively small sample size (n = 8) limits the extent to which these ratings can be generalized to non-specialist users more broadly and should be interpreted as an initial assessment of workflow accessibility. Larger assessments involving more diverse groups of non-specialist users will be needed to establish whether these perceived tradeoffs are consistent across different user groups and settings.

Our cost comparisons focused exclusively on collection and extraction, as downstream steps (PCR, library preparation, and sequencing) were identical across all treatments and therefore did not influence method-specific cost comparisons. While we standardized costs on a per-sample extract basis, we acknowledge that commercial extraction kits are typically packaged for high-throughput processing, which may reduce their cost-effectiveness for small-scale studies or educational settings where fewer samples are processed per batch. We intentionally optimized extraction protocols for simplicity, subsampling membranes (coffee filters and cotton PEDS) to fit within standard 2 mL micro-centrifuge tubes while minimizing additional processing steps. While further refinement of DNA extraction from simple membranes could improve detection sensitivity (e.g., Krsek & Wellington, 1999; Moore & Dowhan, 2002), such optimization was beyond the scope of this study. Future work could explore low cost modifications to enhance yield without compromising simplicity.

### Suggestions for non-specialist end-users

Workflow choice should address the main goal of a survey: broad taxonomic recovery, short field collection time, limited laboratory capacity, or consumables cost (**Tables 2–3**). The costs reported here cover collection and extraction only. Projects must also plan for amplification, sequencing, and bioinformatics, whether these steps are performed in-house or through a partner laboratory.

**Table 3.** Comparison of the five eDNA pipelines tested in this study. Observed vertebrate amplicon sequence variants (ASVs) are totals across samples and both markers for each workflow (Table 1). Strengths, limitations, and suggested use cases summarize trade-offs observed under the study conditions.

| **Pipeline** | **Observed ASVs** | **Key Strengths** | **Key Limitations** | **Suggested Use Case** |
|---|---|---|---|---|
| Coffee-Column | 148 | -Broadest detection of taxa<br>-Highest observed sample coverage (77%) | -Long field sampling time (~1 hr per sample)<br>-Requires centrifuge + heat block<br>-Higher perceived contamination risk | Broad biodiversity surveys where maximal detection of taxa is critical |
| Coffee-QuickExtract | 73 | -Strong detection without requiring centrifuge<br>-Quick laboratory extraction | -Long field sampling time (~1 hr per sample)<br>-Requires heat block<br>-Higher perceived contamination risk | Broad biodiversity surveying with limited laboratory infrastructure |
| Passive-Column | 55 | -Versatile and scalable<br>-Simple field deployment | -Misses rare taxa<br>-Requires centrifuge + heat block | Large-scale, highly replicated, cost-effective monitoring through space and time |
| Passive-QuickExtract | 20 | -Simple workflow<br>-Lowest cost per sample | -Lowest observed ASV richness<br>-Requires many replicates<br>-Lowest retention of extracts through curation (67%) | Rapid monitoring of few common taxa |
| Sylphium-Sylphium | 85 | -Lowest perceived contamination risk<br>-Detects unique taxa<br>-Fully contained system | -Most expensive<br>-Complex laboratory protocol<br>-Requires centrifuge + heat block (fume hood recommended)<br>-Clogs in turbid water<br>-Lowest retention of extracts through curation (67%) | Field surveys where short collection time or room-temperature storage is a priority |

Note: Filtration time for Coffee filter methods increases to ~1 hour in turbid water; Sylphium filters clog rapidly (~1-2 L maximum); passive samplers do not require water to be pushed through a filter.

For broad inventories in streams similar to the one tested, Coffee-Column is a candidate when field and laboratory time are available: it detected the most vertebrate genera (58 across all its extracts and both markers), but coffee filtration averaged about an hour per sample. If extraction time or access to a centrifuge is the main constraint, Coffee-QuickExtract uses the same field collection procedure and reduces extraction time and consumables costs. The trade-off was fewer distinct DNA sequence variants across the workflow: 73 vertebrate ASVs with Coffee-QuickExtract compared with 148 with Coffee-Column (**Table 1**).

Passive-Column is a candidate for pilot surveys where continuous pump operation is impractical (but users have access to column extraction kits and centrifuge), as it recovered more ASVs than Passive-QuickExtract under the conditions tested. Passive-QuickExtract, the least expensive workflow tested, is a starting point for teaching or pilot surveys where simple deployment and processing matters more than exhaustive taxonomic recovery. Whether additional passive samples can close the observed richness gap within a fixed budget remains uncertain.

For surveys focused on particular target species, high overall richness did not guarantee detection of every taxon, and workflows that detected the most taxa overall did not detect all taxa equally. Sylphium is therefore a candidate both when a target species may be missed by higher-richness workflows and when short collection time or room-temperature storage is a priority. It had the shortest average collection time, but the highest consumables cost, and its filters frequently clogged before reaching the target volume (2.5 L). Of the 12 Sylphium filters processed, only two-thirds of biological sample extracts were retained for community analyses (**Table S1**) and its per-sample reliability was lower than its short collection time might suggest. Targeted surveys using this workflow should therefore plan for additional replicates and verify detection against field observations where possible.

Vertebrate eDNA monitoring can give students and community participants a way to connect molecular detections with familiar local wildlife. For example, eDNA water sampling among high-school students improved attitudes towards nature protection and increased interest in biodiversity and ecosystem services (Kitani et al., 2026). Public interest in many vertebrate species can help engage stakeholders, recruit volunteers, and build support for conservation (Colléony et al., 2017; Davies et al., 2018). For deeper student engagement, undergraduate students can also participate in fundraising for eDNA processing costs, data collection and analysis, and manuscript draft revisions (e.g., Nolan et al., 2024). By demonstrating that effective vertebrate monitoring is achievable with simple, accessible methods, we hope to facilitate broader participation in biodiversity research and monitoring, particularly in educational and community science contexts where charismatic taxa can serve as effective entry points for engagement. Our results highlight that no single processing pipeline is optimal for all contexts. Instead, we encourage end-users to select methods based on their primary constraints: detection priority, available equipment, budget, and logistical capacity. By lowering technical and financial barriers, these approaches can broaden participation in freshwater biomonitoring and foster inclusive, community-driven science.

## Conclusion

Simple methods such as gravity-driven coffee filtration, passive samplers, and heat-incubation extraction can lower barriers to hands-on biodiversity research and education. In an urban stream, lower-cost workflows successfully recovered vertebrate eDNA, but simplifying collection or extraction changed which taxa were detected and how many were detected. Coffee-Column recovered the most vertebrate genera. Coffee-QuickExtract reduced laboratory extraction time and consumables costs without shortening field collection, while Passive-QuickExtract had the simplest field deployment and lowest consumables cost but recovered fewer taxa. For routine monitoring or decisions about priority species, practitioners should select a workflow that fits their objectives and capacity, verify performance under local conditions, and include appropriate negative controls. The integration of this study within a university research course further demonstrates the dual benefits of such approaches in advancing biodiversity knowledge while simultaneously building scientific capacity and engagement among students, thus broadening participation in freshwater biodiversity monitoring.

## Acknowledgements

P.K.N. is funded by the EU Interreg Aurora project NORTHDIVeRSITY (20366525). M.T.S. is supported by the Jenny ja Antti Wihuri Foundation (grants: 00240341 and 00250362) and Finnish Cultural Foundation Northern Ostrobothnia Regional Grant (60241593). J.H. and S.P. are funded by the Biodiverse Anthropocenes Research Programme of the University of Oulu, supported by the Research Council of Finland (PROFI6 336449 funding). Course material was funded by the Ecology and Genetics Research Unit of the University of Oulu and the Safeguarding biodiversity through interdisciplinary research on habitat restoration (SAFIRE) Programme of the University of Oulu supported by the Research Council of Finland (PROFI8 365202 funding). Portions of this manuscript were prepared with assistance from Open AI’s ChatGPT (GPT-5) between May 2026 and December 2026. The tool was used to improve clarity, grammar, and flow of the text. All scientific content, data interpretation, and conclusions were developed, verified, and approved by the authors. The AI tool was not used to generate or analyze data, perform statistical analyses or create figures.

## Author contributions

**Conceptualization:** P.K.N., J.H., S.P.

**Methodology:** P.K.N., J.H., S.P., M.T.S.

**Investigation:** P.K.N., N.C.P., S.P.R., J.M.S., V.A.A., K.H.A.K., A.V., M.G., J.H., M.T.S.

**Formal analysis:** P.K.N., S.P.

**Resources:** J.H., S.P.

**Supervision:** P.K.N., J.H., S.P.

**Writing – original draft:** P.K.N.

**Writing – review & editing:** J.H., S.P. (critical feedback and edits); all other authors reviewed and approved the final manuscript.

**Funding acquisition:** J.H., S.P.

## Ethics statement

The study was conducted in accordance with responsible conduct of research guidelines

## Statement on inclusion

Our study brings together authors from different countries, including scientists based in the country where the study was carried out. All authors were engaged early on with the research and study design to ensure a diverse set of perspectives were considered from the onset. Whenever relevant, literature published by scientists from the region was cited.

## Data availability

Raw sequences are deposited in the National Center for Biotechnology Information’s Sequence Read Archive (BioProject: PRJNA1541148). Related data, analyses, and full protocols for each of the five method combinations can be accessed via Zenodo (DOI: https://doi.org/10.5281/zenodo.23240917). R Shiny applications used for student data exploration, while linked in the accompanying data repository, are not central to reproducing the results presented here.

