## Supplementary material for "Evaluating low-cost, low-tech eDNA sampling for vertebrate biomonitoring by non-specialists": Figure S1

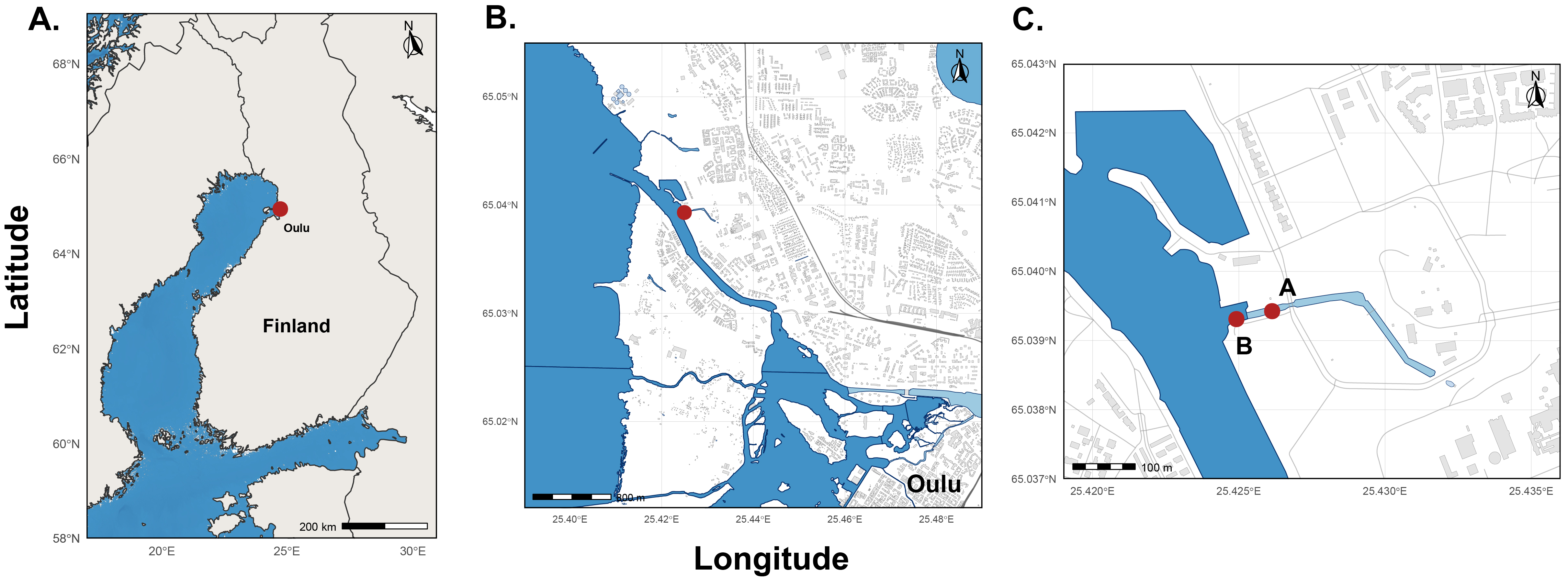
**Figure S1.** (**A**) Location of the study region within the Baltic Sea and Bay of Bothnia, Finland. (**B**) Location of study site within the metropolitan area of Oulu. (**C**) Environmental DNA sampling stations (A and B; red points). Grey areas represent land, blue areas represent water. Projection: Lambert Azimuthal Equal-Area. Datasets courtesy of GEBCO.net and National Land Survey of Finland.
