## Supplementary material for "Evaluating low-cost, low-tech eDNA sampling for vertebrate biomonitoring by non-specialists": Figure S2

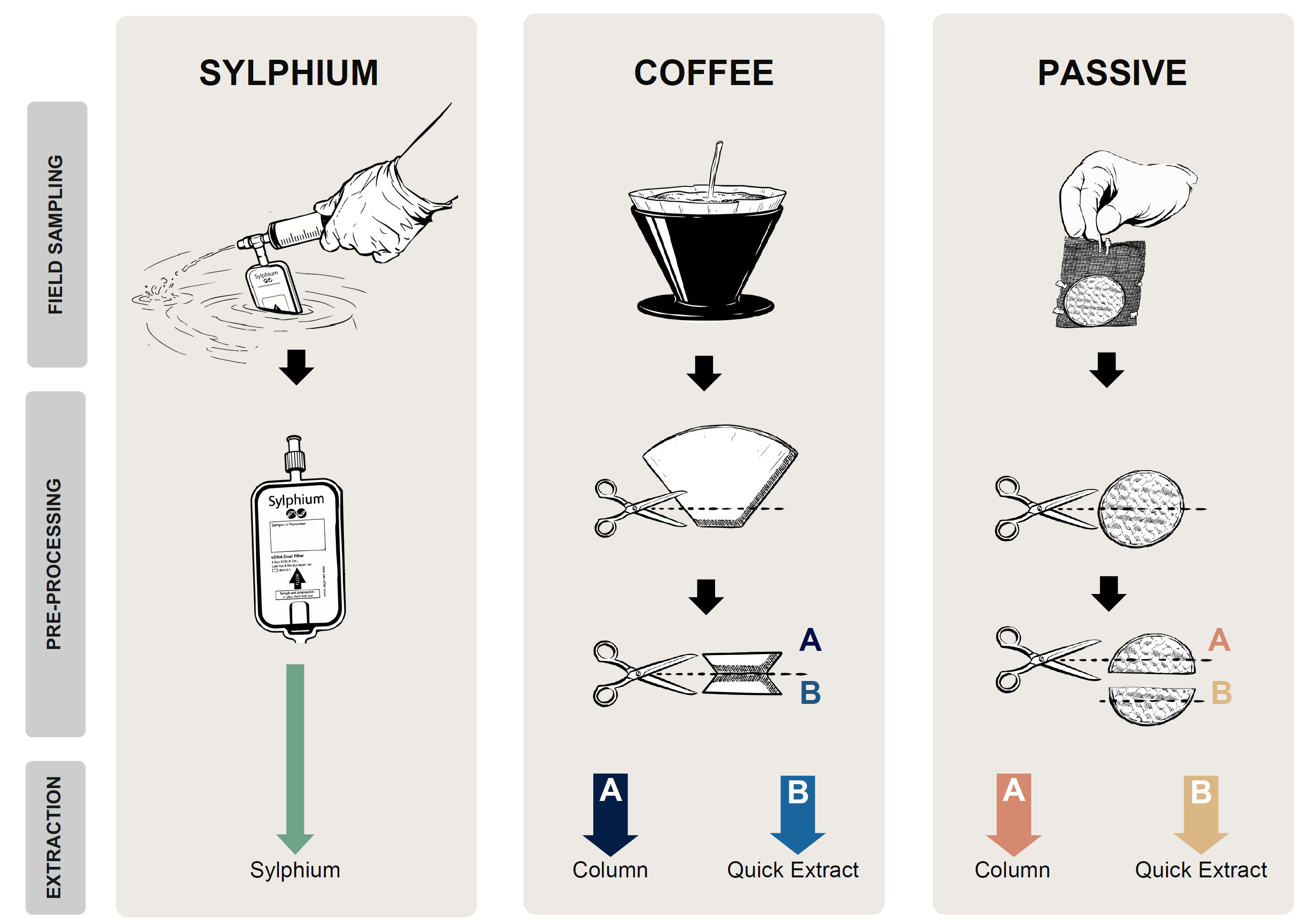
**Figure S2.** Overview of the experimental workflow for comparative eDNA collection, membrane subsampling, and DNA extraction. Waterborne eDNA was collected using three complementary filtration methods: syringe-driven Sylphium filter capsules (“Sylphium”), gravity-driven coffee filters (“Coffee”), and cotton-based passive eDNA samplers (“Passive”; n = 12 biological samples per filtration method). For coffee and passive membranes, each filter was subsampled by sectioning into similarly sized pieces to generate technical replicates (A and B); these subsamples were then processed in parallel using two distinct extraction protocols: silica-based spin columns and QuickExtract heat-incubation. Sylphium capsules were extracted according to the manufacturer’s protocol.
