## Supplementary material for "Evaluating low-cost, low-tech eDNA sampling for vertebrate biomonitoring by non-specialists": Figure S3

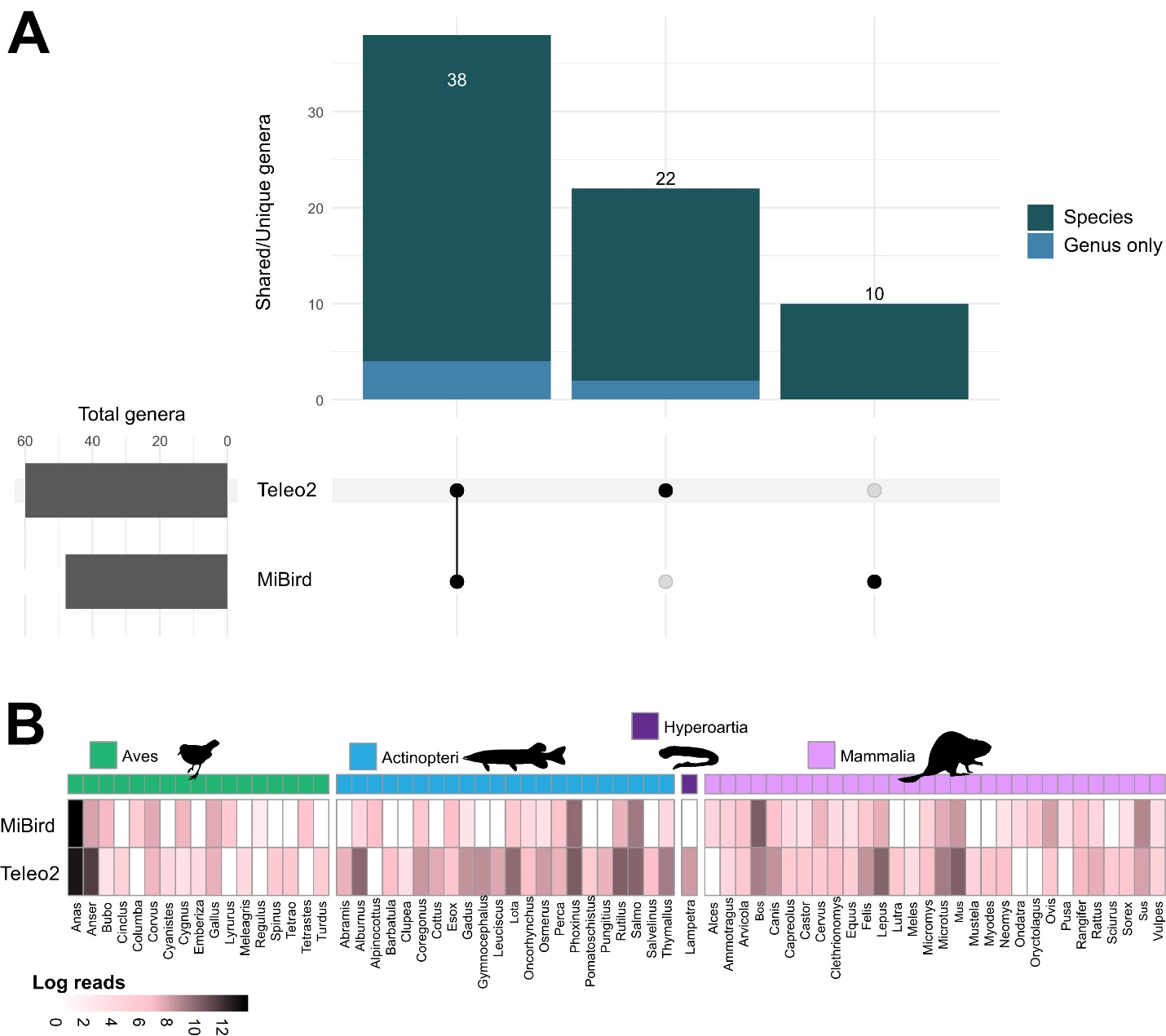

**Figure S3.** Overlap of detected vertebrate genera among markers. (A) The UpSet plot left bar chart shows the total number of vertebrate genera detected by each marker, pooled across all extracts. The bottom dot matrix indicates membership: each vertical column represents a unique combination of markers (both markers, Tele02 only, or MiBird only); filled dots indicate which markers contribute to that combination. The top bar chart shows the total number of genera in each combination, color coded by lowest taxonomic ranking identified. (B) Heatmap of log-transformed, curated and filtered read abundances for vertebrate taxa detected by each marker, grouped by class. Columns represent taxa, rows represent vertebrate markers (MiBird and Tele02), and matrix color intensity reflects relative read abundance (white = absent, black= high).
