## Supplementary material for "Evaluating low-cost, low-tech eDNA sampling for vertebrate biomonitoring by non-specialists": Figure S5

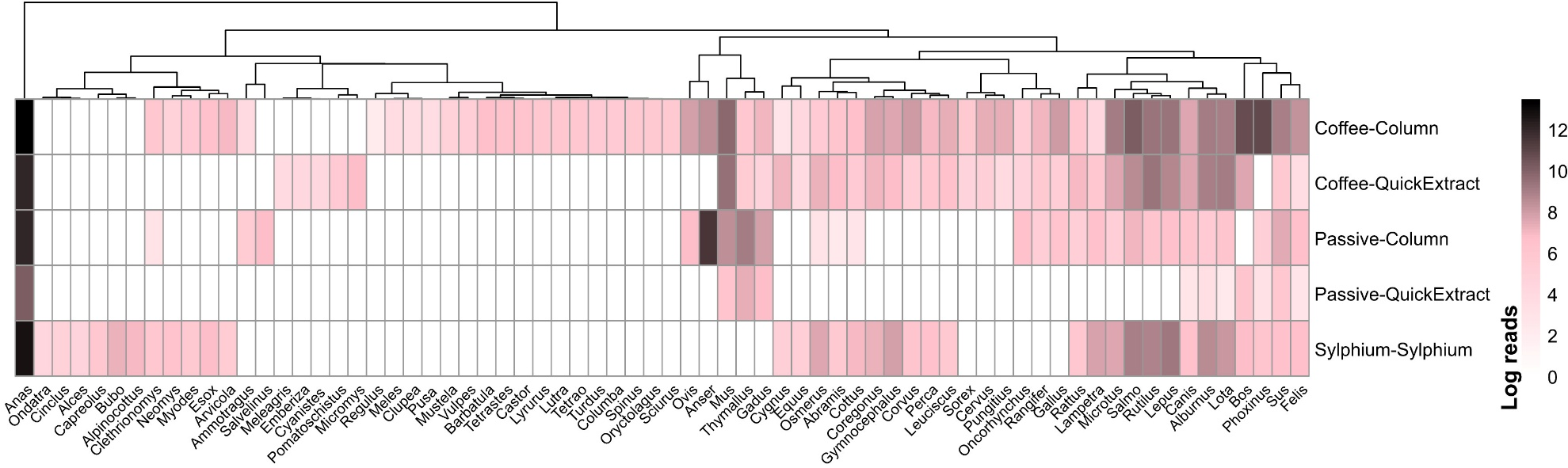

**Figure S5.** Heatmap of log-transformed, curated and filtered read abundances for vertebrate taxa detected across extracts and markers. Rows represent taxa, columns represent methods, and color intensity reflects relative read abundance (white = absent, black = high). Taxa were clustered by similarity in abundance patterns across pipelines using hierarchical clustering.
