## Supplementary material for "Evaluating low-cost, low-tech eDNA sampling for vertebrate biomonitoring by non-specialists": Figure S6

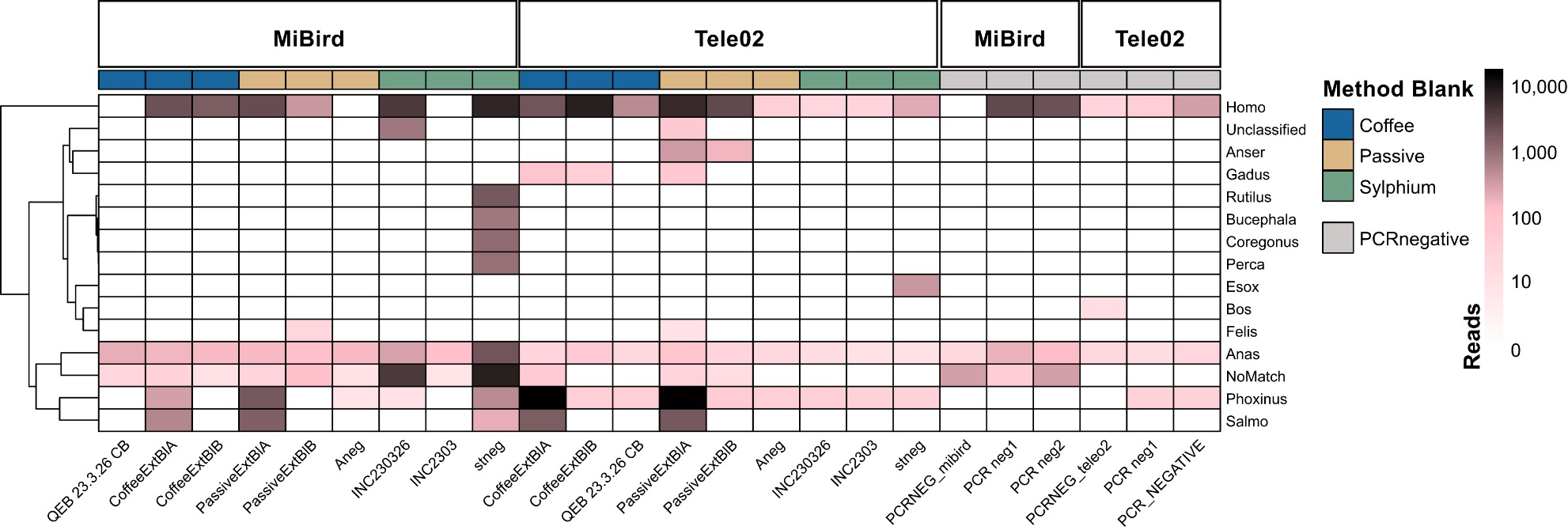

**Figure S6.** Heatmap of APSCALE-processed vertebrate contaminant reads across all control samples and markers (extraction blanks for each filter type and PCR negatives). Amplicon sequence variants (ASVs) were grouped by genus. ASVs unable to be identified to at least the genus level are marked as “Unclassified” whereas those without any match to the reference database are marked as “NoMatch”. Rows represent taxa, columns represent technical replicates (n = 3 per filtration method, n = 6 per workflow). Matrix color intensity reflects relative read abundance (white = absent, black = high). Taxa were clustered by similarity in abundance patterns across pipelines using hierarchical clustering.
