## Supplementary material for "Evaluating low-cost, low-tech eDNA sampling for vertebrate biomonitoring by non-specialists": Figure S7

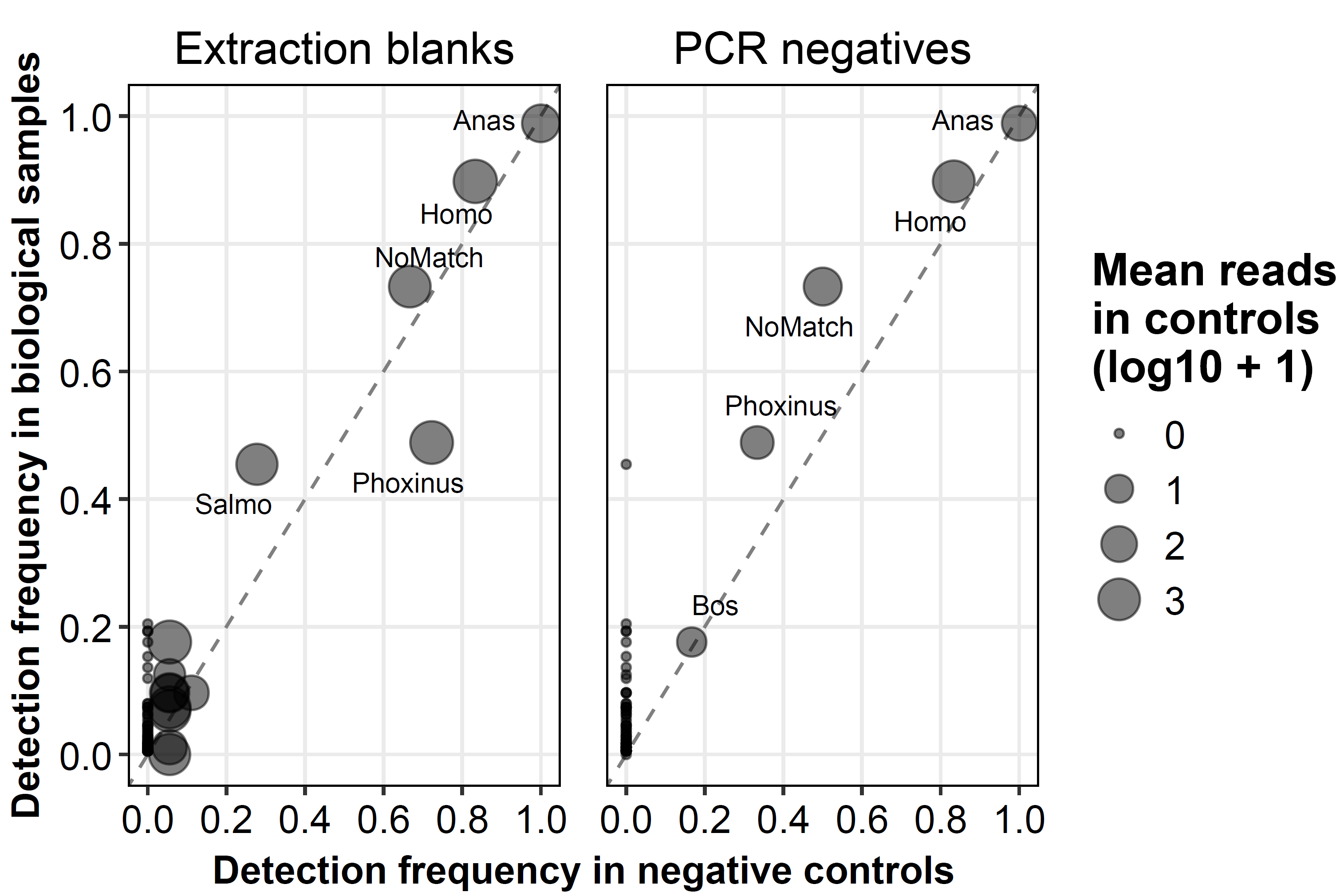

**Figure S7.** Detection frequency of control-associated vertebrate amplicon sequence variants (ASVs) in biological samples versus (A) extraction blanks and (B) PCR negatives. Point size represents mean read abundance in positive control samples pooled across methods and markers. The dashed line indicates equal detection frequencies between controls and biological samples; points below the line indicate higher detection frequency in controls. The five most frequently detected taxa in each control type are labelled.
