## Supplementary material for "Evaluating low-cost, low-tech eDNA sampling for vertebrate biomonitoring by non-specialists": Figure S8

**Table S1.** DNA extract samples retained for multivariate community composition analyses by processing workflow and metabarcoding marker. Values are the number and percentage of extracts retained after decontamination and taxonomic filtering, based on 12 extracts per workflow and 60 per marker. Extracts with no retained amplicon sequence variant (ASV) reads for a given marker were excluded from multivariate analyses for that marker. Percentages are rounded to the nearest whole number.

| **Marker** | **Coffee-Column** | **Coffee-QuickExtract** | **Passive-Column** | **Passive-QuickExtract** | **Sylphium-Sylphium** | **Total** |
| --- | --- | --- | --- | --- | --- | --- |
| MiBird | 12 (100%) | 11 (92%) | 11 (92%) | 8 (67%) | 8 (67%) | 50 (83%) |
| Tele02 | 12 (100%) | 12 (100%) | 12 (100%) | 8 (67%) | 8 (67%) | 52 (87%) |
