## Supplementary material for "Evaluating low-cost, low-tech eDNA sampling for vertebrate biomonitoring by non-specialists": Table S2

**Table S2.** Tukey-adjusted pairwise comparisons among the five eDNA processing workflows for DNA concentration (**Fig. 2A**), vertebrate read retention following subsequent bioinformatic processing (**Fig. 2B**), and observed vertebrate ASV richness (**Fig. 2C**). Estimates represent differences on the log10 scale for DNA concentration, odds ratios for read retention, and rate ratios for ASV richness. Standard errors (SE), test statistics (t- or z-ratios), degrees of freedom (df), and Tukey-adjusted p-values are reported.

|  | **Contrast** | **estimate (log10)** | **odds.ratio** | **SE** | **df** | **t.ratio / z.ratio** | **p.value** |
| --- | --- | --- | --- | --- | --- | --- | --- |
| DNA concentration | CoffeeColumn / CoffeeQuickExtract | 0.204 |  | 0.119 | 82.169 | 1.709 | 0.434 |
|  | CoffeeColumn / PassiveColumn | 0.844 |  | 0.222 | 40.847 | 3.804 | 0.004 |
|  | CoffeeColumn / PassiveQuickExtract | 1.143 |  | 0.222 | 40.847 | 5.153 | < 0.001 |
|  | CoffeeColumn / Sylphium | -0.105 |  | 0.222 | 40.847 | -0.474 | 0.989 |
|  | CoffeeQuickExtract / PassiveColumn | 0.640 |  | 0.222 | 40.847 | 2.884 | 0.046 |
|  | CoffeeQuickExtract / PassiveQuickExtract | 0.939 |  | 0.222 | 40.847 | 4.233 | 0.001 |
|  | CoffeeQuickExtract / Sylphium | -0.309 |  | 0.222 | 40.847 | -1.394 | 0.635 |
|  | PassiveColumn / PassiveQuickExtract | 0.299 |  | 0.119 | 82.169 | 2.506 | 0.099 |
|  | PassiveColumn / Sylphium | -0.949 |  | 0.222 | 40.847 | -4.278 | 0.001 |
|  | PassiveQuickExtract / Sylphium | -1.248 |  | 0.222 | 40.847 | -5.627 | < 0.001 |
| Vertebrate read retention | CoffeeColumn / CoffeeQuickExtract |  | 1.489 | 0.554 |  | 1.070 | 0.822 |
|  | CoffeeColumn / PassiveColumn |  | 2.187 | 0.815 |  | 2.100 | 0.220 |
|  | CoffeeColumn / PassiveQuickExtract |  | 5.827 | 2.299 |  | 4.468 | < 0.001 |
|  | CoffeeColumn / Sylphium |  | 2.291 | 0.897 |  | 2.116 | 0.213 |
|  | CoffeeQuickExtract / PassiveColumn |  | 1.469 | 0.551 |  | 1.024 | 0.844 |
|  | CoffeeQuickExtract / PassiveQuickExtract |  | 3.913 | 1.541 |  | 3.465 | 0.005 |
|  | CoffeeQuickExtract / Sylphium |  | 1.538 | 0.608 |  | 1.090 | 0.812 |
|  | PassiveColumn / PassiveQuickExtract |  | 2.664 | 1.032 |  | 2.528 | 0.084 |
|  | PassiveColumn / Sylphium |  | 1.047 | 0.411 |  | 0.118 | 1.000 |
|  | PassiveQuickExtract / Sylphium |  | 0.393 | 0.160 |  | -2.288 | 0.149 |
| ASVs | CoffeeColumn / CoffeeQuickExtract |  | 2.586 | 0.441 |  | 5.567 | < 0.001 |
|  | CoffeeColumn / PassiveColumn |  | 3.252 | 0.993 |  | 3.861 | 0.001 |
|  | CoffeeColumn / PassiveQuickExtract |  | 12.679 | 4.439 |  | 7.255 | < 0.001 |
|  | CoffeeColumn / Sylphium |  | 2.963 | 0.919 |  | 3.503 | 0.004 |
|  | CoffeeQuickExtract / PassiveColumn |  | 1.258 | 0.394 |  | 0.731 | 0.949 |
|  | CoffeeQuickExtract / PassiveQuickExtract |  | 4.904 | 1.749 |  | 4.457 | < 0.001 |
|  | CoffeeQuickExtract / Sylphium |  | 1.146 | 0.365 |  | 0.429 | 0.993 |
|  | PassiveColumn / PassiveQuickExtract |  | 3.899 | 1.007 |  | 5.268 | < 0.001 |
|  | PassiveColumn / Sylphium |  | 0.911 | 0.293 |  | -0.288 | 0.998 |
|  | PassiveQuickExtract / Sylphium |  | 0.234 | 0.085 |  | -3.997 | 0.001 |
