## Supplementary material for "Evaluating low-cost, low-tech eDNA sampling for vertebrate biomonitoring by non-specialists": Table S3

**Table S3.** Vertebrate read retention through bioinformatic curation for each extract × marker. Columns show the pipeline and marker, the number of reads produced by APSCALE before taxonomic filtering (Apscale_reads), the number remaining after manual taxonomic curation and microDecon decontamination (Decon_reads), the final number of reads retained for ecological analyses (Final_reads), the proportion of APSCALE reads retained (Prop = Final_reads / Apscale_reads), and the curation status of each extract per marker.

| **Sample** | **Pipeline** | **Marker** | **Apscale_reads** | **Decon_reads** | **Final_reads** | **Prop** | **Status** |
| --- | --- | --- | --- | --- | --- | --- | --- |
| ST2-01CA | Coffee-Column | MiBird | 83074 | 82502 | 63317 | 0.76 | retained |
| ST2-02CA | Coffee-Column | MiBird | 23439 | 18473 | 18473 | 0.79 | retained |
| ST2-03CA | Coffee-Column | MiBird | 33961 | 16794 | 16765 | 0.49 | retained |
| ST2-04CA | Coffee-Column | MiBird | 39813 | 38003 | 38003 | 0.95 | retained |
| ST2-05CA | Coffee-Column | MiBird | 71821 | 70413 | 70253 | 0.98 | retained |
| ST2-06CA | Coffee-Column | MiBird | 49104 | 48744 | 47521 | 0.97 | retained |
| ST3-01CA | Coffee-Column | MiBird | 174042 | 170878 | 169991 | 0.98 | retained |
| ST3-02CA | Coffee-Column | MiBird | 63961 | 63780 | 62944 | 0.98 | retained |
| ST3-03CA | Coffee-Column | MiBird | 100744 | 99463 | 99244 | 0.99 | retained |
| ST3-04CA | Coffee-Column | MiBird | 44515 | 32690 | 30614 | 0.69 | retained |
| ST3-05CA | Coffee-Column | MiBird | 44277 | 1507 | 1379 | 0.03 | retained |
| ST3-06CA | Coffee-Column | MiBird | 33007 | 11266 | 10714 | 0.32 | retained |
| ST2-01CA | Coffee-Column | Tele02 | 89533 | 76948 | 31223 | 0.35 | retained |
| ST2-02CA | Coffee-Column | Tele02 | 147 | 139 | 139 | 0.95 | retained |
| ST2-03CA | Coffee-Column | Tele02 | 27261 | 23668 | 21445 | 0.79 | retained |
| ST2-04CA | Coffee-Column | Tele02 | 68254 | 10474 | 10448 | 0.15 | retained |
| ST2-05CA | Coffee-Column | Tele02 | 77334 | 76528 | 59272 | 0.77 | retained |
| ST2-06CA | Coffee-Column | Tele02 | 15997 | 8347 | 8193 | 0.51 | retained |
| ST3-01CA | Coffee-Column | Tele02 | 65979 | 64769 | 52875 | 0.80 | retained |
| ST3-02CA | Coffee-Column | Tele02 | 22002 | 14441 | 11755 | 0.53 | retained |
| ST3-03CA | Coffee-Column | Tele02 | 43949 | 35140 | 33831 | 0.77 | retained |
| ST3-04CA | Coffee-Column | Tele02 | 22038 | 12248 | 10692 | 0.49 | retained |
| ST3-05CA | Coffee-Column | Tele02 | 56435 | 48582 | 39929 | 0.71 | retained |
| ST3-06CA | Coffee-Column | Tele02 | 68360 | 46984 | 32893 | 0.48 | retained |
| ST2-01CB | Coffee-QuickExtract | MiBird | 4367 | 3485 | 2888 | 0.66 | retained |
| ST2-02CB | Coffee-QuickExtract | MiBird | 7882 | 5574 | 5432 | 0.69 | retained |
| ST2-03CB | Coffee-QuickExtract | MiBird | 979 | 0 | 0 | 0.00 | zero_after_decontamination |
| ST2-04CB | Coffee-QuickExtract | MiBird | 4177 | 4168 | 3455 | 0.83 | retained |
| ST2-05CB | Coffee-QuickExtract | MiBird | 28285 | 27730 | 27730 | 0.98 | retained |
| ST2-06CB | Coffee-QuickExtract | MiBird | 17190 | 17160 | 15624 | 0.91 | retained |
| ST3-01CB | Coffee-QuickExtract | MiBird | 41732 | 595 | 595 | 0.01 | retained |
| ST3-02CB | Coffee-QuickExtract | MiBird | 10468 | 10460 | 10284 | 0.98 | retained |
| ST3-03CB | Coffee-QuickExtract | MiBird | 29175 | 908 | 887 | 0.03 | retained |
| ST3-04CB | Coffee-QuickExtract | MiBird | 11052 | 11052 | 11052 | 1.00 | retained |
| ST3-05CB | Coffee-QuickExtract | MiBird | 10838 | 10645 | 10645 | 0.98 | retained |
| ST3-06CB | Coffee-QuickExtract | MiBird | 3724 | 775 | 710 | 0.19 | retained |
| ST2-01CB | Coffee-QuickExtract | Tele02 | 32619 | 32369 | 557 | 0.02 | retained |
| ST2-02CB | Coffee-QuickExtract | Tele02 | 3935 | 1875 | 1762 | 0.45 | retained |
| ST2-03CB | Coffee-QuickExtract | Tele02 | 27816 | 26784 | 22167 | 0.80 | retained |
| ST2-04CB | Coffee-QuickExtract | Tele02 | 492 | 229 | 151 | 0.31 | retained |
| ST2-05CB | Coffee-QuickExtract | Tele02 | 45827 | 21348 | 21212 | 0.46 | retained |
| ST2-06CB | Coffee-QuickExtract | Tele02 | 1443 | 1149 | 860 | 0.60 | retained |
| ST3-01CB | Coffee-QuickExtract | Tele02 | 58694 | 32044 | 28253 | 0.48 | retained |
| ST3-02CB | Coffee-QuickExtract | Tele02 | 669 | 326 | 319 | 0.48 | retained |
| ST3-03CB | Coffee-QuickExtract | Tele02 | 78523 | 63913 | 54716 | 0.70 | retained |
| ST3-04CB | Coffee-QuickExtract | Tele02 | 2811 | 2313 | 1910 | 0.68 | retained |
| ST3-05CB | Coffee-QuickExtract | Tele02 | 1605 | 980 | 8 | 0.01 | retained |
| ST3-06CB | Coffee-QuickExtract | Tele02 | 36947 | 26837 | 17064 | 0.46 | retained |
| ST2-01PA | Passive-Column | MiBird | 11316 | 654 | 574 | 0.05 | retained |
| ST2-02PA | Passive-Column | MiBird | 16936 | 4991 | 4862 | 0.29 | retained |
| ST2-03PA | Passive-Column | MiBird | 4511 | 3959 | 3881 | 0.86 | retained |
| ST2-04PA | Passive-Column | MiBird | 40112 | 39817 | 36294 | 0.90 | retained |
| ST2-05PA | Passive-Column | MiBird | 45942 | 45827 | 45025 | 0.98 | retained |
| ST2-06PA | Passive-Column | MiBird | 85372 | 8 | 8 | 0.00 | retained |
| ST3-01PA | Passive-Column | MiBird | 3967 | 3118 | 2995 | 0.76 | retained |
| ST3-02PA | Passive-Column | MiBird | 2750 | 573 | 480 | 0.17 | retained |
| ST3-03PA | Passive-Column | MiBird | 4723 | 0 | 0 | 0.00 | zero_after_decontamination |
| ST3-04PA | Passive-Column | MiBird | 5431 | 5245 | 3172 | 0.58 | retained |
| ST3-05PA | Passive-Column | MiBird | 6721 | 6577 | 6473 | 0.96 | retained |
| ST3-06PA | Passive-Column | MiBird | 29458 | 29084 | 22847 | 0.78 | retained |
| ST2-01PA | Passive-Column | Tele02 | 56236 | 35531 | 2793 | 0.05 | retained |
| ST2-02PA | Passive-Column | Tele02 | 27126 | 10004 | 2631 | 0.10 | retained |
| ST2-03PA | Passive-Column | Tele02 | 12288 | 9528 | 4481 | 0.36 | retained |
| ST2-04PA | Passive-Column | Tele02 | 35971 | 33071 | 7700 | 0.21 | retained |
| ST2-05PA | Passive-Column | Tele02 | 12895 | 8054 | 5021 | 0.39 | retained |
| ST2-06PA | Passive-Column | Tele02 | 32375 | 29900 | 29890 | 0.92 | retained |
| ST3-01PA | Passive-Column | Tele02 | 12339 | 4372 | 4198 | 0.34 | retained |
| ST3-02PA | Passive-Column | Tele02 | 16211 | 15887 | 10730 | 0.66 | retained |
| ST3-03PA | Passive-Column | Tele02 | 105785 | 105711 | 105711 | 1.00 | retained |
| ST3-04PA | Passive-Column | Tele02 | 25721 | 18149 | 168 | 0.01 | retained |
| ST3-05PA | Passive-Column | Tele02 | 6208 | 4316 | 470 | 0.08 | retained |
| ST3-06PA | Passive-Column | Tele02 | 16296 | 14048 | 560 | 0.03 | retained |
| ST2-01PB | Passive-QuickExtract | MiBird | 6348 | 260 | 0 | 0.00 | zero_after_taxon_filter |
| ST2-02PB | Passive-QuickExtract | MiBird | 4036 | 2278 | 119 | 0.03 | retained |
| ST2-03PB | Passive-QuickExtract | MiBird | 405 | 28 | 28 | 0.07 | retained |
| ST2-04PB | Passive-QuickExtract | MiBird | 2393 | 2393 | 857 | 0.36 | retained |
| ST2-05PB | Passive-QuickExtract | MiBird | 5816 | 1750 | 1692 | 0.29 | retained |
| ST2-06PB | Passive-QuickExtract | MiBird | 5135 | 4907 | 4823 | 0.94 | retained |
| ST3-01PB | Passive-QuickExtract | MiBird | 479 | 25 | 0 | 0.00 | zero_after_taxon_filter |
| ST3-02PB | Passive-QuickExtract | MiBird | 257 | 257 | 206 | 0.80 | retained |
| ST3-03PB | Passive-QuickExtract | MiBird | 5010 | 4304 | 1402 | 0.28 | retained |
| ST3-04PB | Passive-QuickExtract | MiBird | 1066 | 154 | 0 | 0.00 | zero_after_taxon_filter |
| ST3-05PB | Passive-QuickExtract | MiBird | 1868 | 10 | 0 | 0.00 | zero_after_taxon_filter |
| ST3-06PB | Passive-QuickExtract | MiBird | 1847 | 1764 | 1717 | 0.93 | retained |
| ST2-01PB | Passive-QuickExtract | Tele02 | 17648 | 235 | 235 | 0.01 | retained |
| ST2-02PB | Passive-QuickExtract | Tele02 | 23959 | 3714 | 1892 | 0.08 | retained |
| ST2-03PB | Passive-QuickExtract | Tele02 | 2451 | 1472 | 891 | 0.36 | retained |
| ST2-04PB | Passive-QuickExtract | Tele02 | 1915 | 1811 | 0 | 0.00 | zero_after_taxon_filter |
| ST2-05PB | Passive-QuickExtract | Tele02 | 1895 | 1117 | 18 | 0.01 | retained |
| ST2-06PB | Passive-QuickExtract | Tele02 | 364 | 310 | 310 | 0.85 | retained |
| ST3-01PB | Passive-QuickExtract | Tele02 | 2435 | 1077 | 557 | 0.23 | retained |
| ST3-02PB | Passive-QuickExtract | Tele02 | 12651 | 5718 | 1616 | 0.13 | retained |
| ST3-03PB | Passive-QuickExtract | Tele02 | 3365 | 3252 | 0 | 0.00 | zero_after_taxon_filter |
| ST3-04PB | Passive-QuickExtract | Tele02 | 77 | 29 | 29 | 0.38 | retained |
| ST3-06PB | Passive-QuickExtract | Tele02 | 3086 | 2871 | 287 | 0.09 | retained |
| ST2-01S | Sylphium-Sylphium | MiBird | 128643 | 126596 | 126214 | 0.98 | retained |
| ST2-02S | Sylphium-Sylphium | MiBird | 1863 | 1849 | 0 | 0.00 | zero_after_taxon_filter |
| ST2-04S | Sylphium-Sylphium | MiBird | 8741 | 4727 | 2766 | 0.32 | retained |
| ST2-05S | Sylphium-Sylphium | MiBird | 6333 | 5547 | 5136 | 0.81 | retained |
| ST2-06S | Sylphium-Sylphium | MiBird | 123055 | 122777 | 122556 | 1.00 | retained |
| ST3-01S | Sylphium-Sylphium | MiBird | 7499 | 6908 | 5520 | 0.74 | retained |
| ST3-02S | Sylphium-Sylphium | MiBird | 10110 | 6814 | 2291 | 0.23 | retained |
| ST3-03S | Sylphium-Sylphium | MiBird | 5231 | 2429 | 2429 | 0.46 | retained |
| ST3-04S | Sylphium-Sylphium | MiBird | 830 | 67 | 67 | 0.08 | retained |
| ST3-05S | Sylphium-Sylphium | MiBird | 475 | 0 | 0 | 0.00 | zero_after_decontamination |
| ST3-06S | Sylphium-Sylphium | MiBird | 8 | 0 | 0 | 0.00 | zero_after_decontamination |
| ST2-01S | Sylphium-Sylphium | Tele02 | 95287 | 92999 | 75520 | 0.79 | retained |
| ST2-03S | Sylphium-Sylphium | Tele02 | 8471 | 4764 | 1455 | 0.17 | retained |
| ST2-04S | Sylphium-Sylphium | Tele02 | 248 | 90 | 90 | 0.36 | retained |
| ST2-05S | Sylphium-Sylphium | Tele02 | 1237 | 944 | 645 | 0.52 | retained |
| ST2-06S | Sylphium-Sylphium | Tele02 | 16705 | 15919 | 15587 | 0.93 | retained |
| ST3-01S | Sylphium-Sylphium | Tele02 | 394 | 231 | 196 | 0.50 | retained |
| ST3-02S | Sylphium-Sylphium | Tele02 | 320 | 105 | 9 | 0.03 | retained |
| ST3-03S | Sylphium-Sylphium | Tele02 | 865 | 525 | 75 | 0.09 | retained |
| ST3-04S | Sylphium-Sylphium | Tele02 | 57194 | 32271 | 30182 | 0.53 | retained |
| ST3-05S | Sylphium-Sylphium | Tele02 | 18836 | 17485 | 8294 | 0.44 | retained |
