## Supplementary material for "Evaluating low-cost, low-tech eDNA sampling for vertebrate biomonitoring by non-specialists": Table S4

**Table S4.** List of taxa assigned at the species level, color-coded according to their EU legal status under the Birds and Habitats Directives: green denotes species listed under Annex I of the Birds Directive (BD; n = 3; requiring Special Protection Areas); blue denotes species listed under Annexes II or IV of the Habitats Directive (HD; n = 3; requiring conservation monitoring or strict protection); red denotes invasive alien species (IAS; n = 6; based on national and EU lists compiled from vieraslajit.fi); grey denotes domestic species not occurring naturally in our study region.

| **Marker(s)** | **Class** | **Order** | **Family** | **Genus** | **Species** | **Coffee-Column** | **Coffee-QuickExtract** | **Passive-Column** | **Passive-QuickExtract** | **Sylphium-Sylphium** |
| --- | --- | --- | --- | --- | --- | --- | --- | --- | --- | --- |
| Tele02 | Actinopteri | Clupeiformes | Clupeidae | *Clupea* | *Clupea harengus* | X |  |  |  |  |
| Tele02 | Actinopteri | Cypriniformes | Leuciscidae | *Abramis* | *Abramis brama* | X | X | X |  | X |
| Tele02 | Actinopteri | Cypriniformes | Leuciscidae | *Alburnus* | *Alburnus alburnus* | X | X | X | X | X |
| Tele02 | Actinopteri | Cypriniformes | Leuciscidae | *Leuciscus* | *Leuciscus idus/leuciscus* | X | X |  |  | X |
| MiBird, Tele02 | Actinopteri | Cypriniformes | Leuciscidae | *Phoxinus* | *Phoxinus phoxinus* | X |  | X | X | X |
| MiBird, Tele02 | Actinopteri | Cypriniformes | Leuciscidae | *Rutilus* | *Rutilus rutilus* | X | X | X |  | X |
| Tele02 | Actinopteri | Cypriniformes | Nemacheilidae | *Barbatula* | *Barbatula barbatula* | X |  |  |  |  |
| MiBird, Tele02 | Actinopteri | Esociformes | Esocidae | *Esox* | *Esox lucius* | X |  |  |  | X |
| Tele02 | Actinopteri | Gadiformes | Gadidae | *Gadus* | *Gadus morhua* | X |  |  |  |  |
| MiBird, Tele02 | Actinopteri | Gadiformes | Lotidae | *Lota* | *Lota lota* | X | X | X | X | X |
| Tele02 | Actinopteri | Gobiiformes | Gobiidae | *Pomatoschistus* | *Pomatoschistus minutus* |  | X |  |  |  |
| MiBird, Tele02 | Actinopteri | Osmeriformes | Osmeridae | *Osmerus* | *Osmerus eperlanus* | X | X | X |  | X |
| MiBird | Actinopteri | Perciformes | Cottidae | *Alpinocottus* | *Alpinocottus poecilopus* |  |  |  |  | X |
| Tele02 | Actinopteri | Perciformes | Cottidae | *Cottus* | *Cottus gobio* | X | X | X |  | X |
| Tele02 | Actinopteri | Perciformes | Gasterosteidae | *Pungitius* | *Pungitius pungitius* | X | X |  |  |  |
| Tele02 | Actinopteri | Perciformes | Percidae | *Gymnocephalus* | *Gymnocephalus cernua* | X | X |  |  | X |
| MiBird, Tele02 | Actinopteri | Perciformes | Percidae | *Perca* | *Perca fluviatilis* | X | X |  |  | X |
| Tele02 | Actinopteri | Salmoniformes | Salmonidae | *Coregonus* | *Coregonus albula* | X | X |  |  | X |
| MiBird, Tele02 | Actinopteri | Salmoniformes | Salmonidae | *Coregonus* | *Coregonus lavaretus* | X | X |  |  | X |
| Tele02 | Actinopteri | Salmoniformes | Salmonidae | *Oncorhynchus* | *Oncorhynchus mykiss* (IAS) | X | X |  |  |  |
| MiBird, Tele02 | Actinopteri | Salmoniformes | Salmonidae | *Salmo* | *Salmo salar* (HD) | X | X | X |  | X |
| MiBird, Tele02 | Actinopteri | Salmoniformes | Salmonidae | *Salmo* | *Salmo trutta* | X | X | X |  | X |
| Tele02 | Actinopteri | Salmoniformes | Salmonidae | *Salvelinus* | *Salvelinus fontinalis* (IAS) |  |  | X |  |  |
| MiBird, Tele02 | Actinopteri | Salmoniformes | Salmonidae | *Thymallus* | *Thymallus thymallus* | X | X | X | X |  |
| MiBird, Tele02 | Aves | Anseriformes | Anatidae | *Anas* | *Anas crecca* |  | X |  |  | X |
| MiBird, Tele02 | Aves | Anseriformes | Anatidae | *Anas* | *Anas platyrhynchos* | X | X | X | X | X |
| MiBird, Tele02 | Aves | Anseriformes | Anatidae | *Anser* | *Anser anser* | X |  | X |  |  |
| MiBird | Aves | Columbiformes | Columbidae | *Columba* | *Columba livia* | X |  |  |  |  |
| MiBird, Tele02 | Aves | Galliformes | Phasianidae | *Gallus* | *Gallus gallus*† | X | X | X |  |  |
| MiBird | Aves | Galliformes | Phasianidae | *Lyrurus* | *Lyrurus tetrix* (BD) | X |  |  |  |  |
| Tele02 | Aves | Galliformes | Phasianidae | *Meleagris* | *Meleagris gallopavo*† |  | X |  |  |  |
| Tele02 | Aves | Galliformes | Phasianidae | *Tetrao* | *Tetrao urogallus* (BD) | X |  |  |  |  |
| MiBird | Aves | Galliformes | Phasianidae | *Tetrastes* | *Tetrastes bonasia* | X |  |  |  |  |
| Tele02 | Aves | Passeriformes | Cinclidae | *Cinclus* | *Cinclus cinclus* |  |  |  |  | X |
| Tele02 | Aves | Passeriformes | Fringillidae | *Emberiza* | *Emberiza citrinella* |  | X |  |  |  |
| Tele02 | Aves | Passeriformes | Paridae | *Cyanistes* | *Cyanistes caeruleus* |  | X |  |  |  |
| MiBird | Aves | Passeriformes | Regulidae | *Regulus* | *Regulus regulus* | X |  |  |  |  |
| MiBird | Aves | Strigiformes | Strigidae | *Bubo* | *Bubo bubo* (BD) |  |  |  |  | X |
| Tele02 | Hyperoartia | Petromyzontiformes | Petromyzontidae | *Lampetra* | *Lampetra planeri* (HD) | X | X | X |  | X |
| MiBird, Tele02 | Mammalia | Artiodactyla | Bovidae | *Bos* | *Bos taurus*† | X | X |  | X | X |
| MiBird, Tele02 | Mammalia | Artiodactyla | Bovidae | *Ovis* | *Ovis aries*† | X |  | X |  |  |
| MiBird | Mammalia | Artiodactyla | Cervidae | *Alces* | *Alces alces* |  |  |  |  | X |
| MiBird, Tele02 | Mammalia | Artiodactyla | Cervidae | *Capreolus* | *Capreolus capreolus* |  |  |  |  | X |
| MiBird, Tele02 | Mammalia | Artiodactyla | Cervidae | *Rangifer* | *Rangifer tarandus* | X | X | X |  |  |
| MiBird, Tele02 | Mammalia | Artiodactyla | Suidae | *Sus* | *Sus scrofa* | X | X | X | X | X |
| MiBird, Tele02 | Mammalia | Carnivora | Canidae | *Canis* | *Canis lupus* (HD)† | X | X | X | X | X |
| MiBird, Tele02 | Mammalia | Carnivora | Canidae | *Vulpes* | *Vulpes vulpes* | X |  |  |  |  |
| MiBird, Tele02 | Mammalia | Carnivora | Felidae | *Felis* | *Felis catus*† | X | X | X | X | X |
| Tele02 | Mammalia | Carnivora | Mustelidae | *Lutra* | *Lutra lutra* (HD) | X |  |  |  |  |
| Tele02 | Mammalia | Carnivora | Mustelidae | *Meles* | *Meles meles* | X |  |  |  |  |
| Tele02 | Mammalia | Carnivora | Mustelidae | *Mustela* | *Mustela erminea* | X |  |  |  |  |
| MiBird, Tele02 | Mammalia | Eulipotyphla | Soricidae | *Neomys* | *Neomys fodiens* | X |  |  |  | X |
| MiBird, Tele02 | Mammalia | Eulipotyphla | Soricidae | *Sorex* | *Sorex araneus* | X | X |  |  |  |
| MiBird, Tele02 | Mammalia | Lagomorpha | Leporidae | *Lepus* | *Lepus europaeus* | X | X |  |  | X |
| MiBird, Tele02 | Mammalia | Lagomorpha | Leporidae | *Lepus* | *Lepus timidus* | X | X | X |  | X |
| MiBird | Mammalia | Lagomorpha | Leporidae | *Oryctolagus* | *Oryctolagus cuniculus* (IAS) | X |  |  |  |  |
| MiBird, Tele02 | Mammalia | Perissodactyla | Equidae | *Equus* | *Equus caballus*† | X | X |  |  | X |
| MiBird, Tele02 | Mammalia | Rodentia | Castoridae | *Castor* | *Castor canadensis* (IAS) | X |  |  |  |  |
| MiBird, Tele02 | Mammalia | Rodentia | Cricetidae | *Arvicola* | *Arvicola amphibius* | X |  |  |  | X |
| MiBird, Tele02 | Mammalia | Rodentia | Cricetidae | *Clethrionomys* | *Clethrionomys rutilus* | X |  | X |  | X |
| MiBird, Tele02 | Mammalia | Rodentia | Cricetidae | *Microtus* | *Microtus agrestis* | X | X | X |  | X |
| Tele02 | Mammalia | Rodentia | Cricetidae | *Myodes* | *Myodes glareolus* | X |  |  |  | X |
| MiBird | Mammalia | Rodentia | Cricetidae | *Ondatra* | *Ondatra zibethicus* (IAS) |  |  |  |  | X |
| MiBird, Tele02 | Mammalia | Rodentia | Muridae | *Micromys* | *Micromys minutus* |  | X |  |  |  |
| MiBird, Tele02 | Mammalia | Rodentia | Muridae | *Mus* | *Mus musculus* | X | X | X | X |  |
| MiBird, Tele02 | Mammalia | Rodentia | Muridae | *Rattus* | *Rattus norvegicus* (IAS) | X | X | X |  | X |
| Tele02 | Mammalia | Rodentia | Sciuridae | *Sciurus* | *Sciurus vulgaris* | X |  |  |  |  |

†Note: Taxonomic assignments at the species level may represent either wild or domesticated forms, as the mitochondrial 12S marker does not reliably differentiate between them (e.g., *Canis lupus*/*C. lupus familiaris*).
